# Characterization, detection, and quantification of circulating cell-free mitochondria in healthy and cancer individuals

**DOI:** 10.64898/2026.12.23.776327

**Authors:** A.R. Thierry, C. Sanchez, S. Swart, L. Brichet, C. Venter, B. Pastor, B. Roch, M. Baldo, C. Prevostel, E. Pisareva, E. Pretorius

## Abstract

This study aimed to further characterize and quantify circulating extracellular mitochondria (Ex-Mito). The ex-Mito were analyzed using quantitative polymerase chain reaction (qPCR), fluorescence microscopy, and scanning transmission electron microscopy (STEM), and high-throughput sequencing (Illumina and Nanopore). Whole blood or plasma (prepared with or without platelet activation inhibition) samples were collected from healthy individuals (HI; n=29) or patients with stage I–III non-small cell lung cancer (NSCLC; n=10). Nanopore sequencing reveals the predominant presence of full-length mitochondrial genomes in plasma, providing strong evidence for structurally intact circulating mitochondria. Differential centrifugation provides further evidence of the existence of mtDNA-containing particles consistent with intact organelles and is a simple means of estimating the number and abundance of Ex-Mito. STEM and fluorescence microscopy, confirm the presence of intact extracellular mitochondria in HI, either free or within extracellular vesicles, and associated with platelets, microclots, and extracellular DNA fibers. In NSCLC, total mtDNA levels are increased, with a modest rise in Ex-Mito but a marked elevation in highly fragmented mtDNA, suggesting enhanced degradation. These findings establish Ex-Mito as a detectable and quantifiable circulating entity and provide a practical framework for future basic and applied studies such as Ex-Mito transplantation and biomarker development.

## Introduction

In recent years, circulating extracellular mitochondria (Ex-Mito), defined as intact or partially intact mitochondria detectable in blood [^1^], or extracellularly under specific physiological conditions [^2–6^], have emerged as a novel biological circulating entity the identification of which opens new avenues for basic and clinical research. However, their biological origin, abundance, and clinical significance remain only partially explored. Early studies focused primarily on circulating cell-free mitochondrial DNA (cir-mtDNA), which has been associated with inflammation, trauma, cancer, and aging, while structurally intact [^1,7–9^] respiration-competent circulating mitochondria [^1^] have only been reported very recently. These Ex-Mito were detected in the plasma, and were found to retain membrane potential and enzymatic activity, suggesting that they could represent functional extracellular organelles, rather than cellular debris. Suspected sources of Ex-Mito include platelets, immune cells, endothelial cells, and tumor cells, released through active secretion, EVs, or cell stress–associated mechanisms [^5,10,11^]. Growing interest has been undermined by methodological heterogeneity and the lack of standardized detection strategies, making cross-study comparisons difficult and thus slowing progress in this field.

The reliable characterization and quantification of Ex-Mito present significant technical challenges. Distinguishing intact mitochondria from mitochondrial fragments, vesicle-associated mtDNA and contaminating platelets requires careful sample processing and multimodal analytical approaches. While previous studies have employed a range of techniques, including flow cytometry, electron microscopy, immunodetection of mitochondrial proteins, and functional assays, yet no consensus framework yet exists for defining or measuring Ex-Mito. As a result, reported concentrations vary widely, and fundamental questions regarding their physiological baseline levels in healthy individuals remain unanswered. In cancer, mitochondrial biology is drastically altered, with changes in mitochondrial metabolism, dynamics, and stress signaling contributing to tumor progression and systemic effects [^12,13^]. Tumor-derived factors and host responses may influence the release of mitochondria into circulation, raising the possibility that Ex-Mito could serve as biomarkers of the presence, severity, or systemic metabolic state of the disease [^10^]. However, direct comparisons of Ex-Mito in healthy individuals and cancer patients using standardized quantitative methodologies are scarce.

In this study, we combine optimized blood processing protocols with complementary structural, molecular, and omics analyses to systematically characterize, detect, and quantify Ex-Mito in healthy donors and individuals with cancer. We provide a solid foundation for Ex-Mito research in human plasma, clarifying their core biological features and highlighting cancer-related changes.

## Results

### Detection of full-length mitochondrial genomes in plasma by Nanopore sequencing

Nanopore technology enables the detection of long DNA molecules, in contrast to next-generation sequencing (NGS) methods, which are generally limited to fragments shorter than ∼1,000 bp. Nanopore sequencing was performed on DNA extracted from 16G pellet samples (obtained by centrifugation at 16,000 × g of plasma previously centrifuged at 1,200 × g; see Materials and Methods). The resulting fragment size distribution showed highly similar profiles across three healthy individuals (HI), each characterized by a single monomodal peak centered at approximately 16.5 kb (Figure 1 A–C). For clarity, profiles are shown up to 18 kb, as no peaks beyond this size were observed. All samples also exhibited a gradual fragment frequency increase in signal toward smaller fragment sizes down to ∼1 kb suggesting fragment degradation. The three samples shown are representative of more than a dozen samples analyzed to date, in which a dominant fragment population with a 16–17 kb optimum was consistently detected. In three illustrative HI pellet samples, the DNA fragment frequency corresponding to the monomodal 16,000–17,000 bp population peaked at 0.14, 0.30, and 0.42, highlighting variability. This population size corresponds closely to the full-length human mitochondrial genome (∼16,569 bp), indicating the presence of intact mitochondrial genomes in plasma. The absolute number of DNA fragments within the monomodal 16,000–17,000 bp population peaked at 21, 26, and 37 in three representative HI pellet samples (insets in Figure 1D–F). In these three same samples, fragments shorter than 16,000 bp accounted for 9.5%, 49.1%, and 78.7% of the total DNA mass (Figure 1E, D, and F, respectively). Although the majority of cir-mtDNA mass is associated with 16–17 kb fragments, shorter fragments represent a substantial fraction and are particularly prominent at the lower end of the size spectrum.

**Figure 1:**
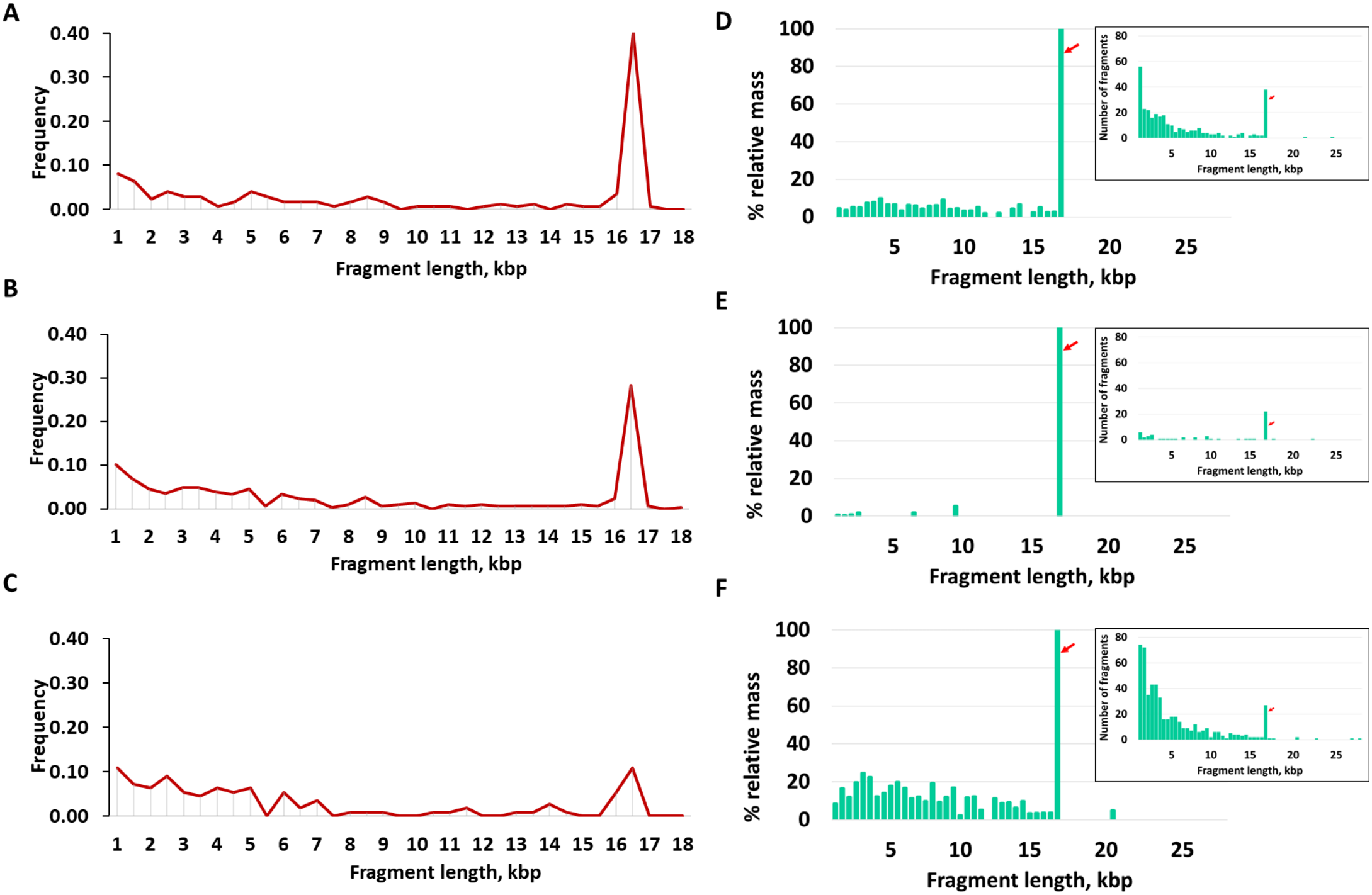
CirmtDNA fragment size profile as determined by Nanopore sequencing. Nanopore sequencing was performed on DNA extracted from the 16 G pellet obtained from blood samples of three healthy donors **(A–C)**. The 16G pellet was generated as described in the Materials and Methods section and corresponds to the pellet obtained after centrifugation at 16,000 x g of plasma previously isolated by an initial centrifugation step at 1,200 x g. Fragment size distributions are shown up to 18 kb, as no significant peaks or fragment counts were observed beyond this size. **(D–F)** Relative cir-mtDNA mass, expressed as a proportion of the DNA mass corresponding to fragments in the 16–17 kb range, is shown for three additional representative HI pellet samples. Insets in panels **D–F** display the absolute number of DNA fragments as a function of fragment size for each sample.

### A physical approach for quantifying Ex-Mito

To investigate the impact of pre-analytical variables, including plasma preparation and procedures and blood tube types, on total circulating mitochondrial DNA (cir-mtDNA) measurements, the concentrations of total cir-mtDNA concentrations of five healthy individuals were quantified using qPCR (Figure 2A). Abbreviations and protoles are summarized in figure 2B.

**Figure 2:**
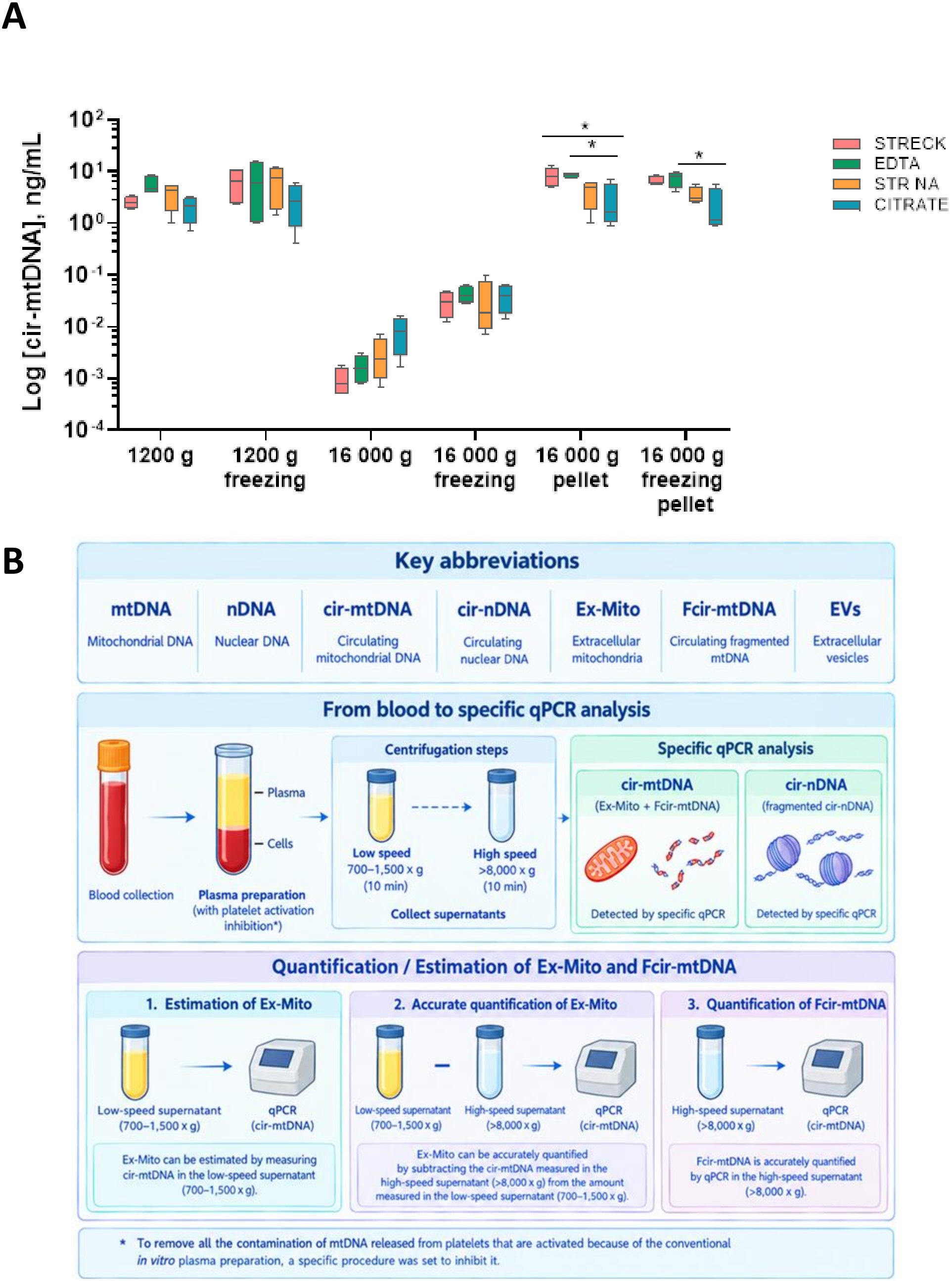
Impact of pre-analytical conditions and description of the experimental protocol. **A**, Comparison of the mtDNA concentration determined from various pre-analytical conditions and use of four different blood collection tubes. Cir-mtDNA concentrations (ng/ml of plasma, log scale) was quantified after centrifugation at 1,200 x g or 16,000 x g, with or without freezing, and in supernatant or pellet fractions, as indicated. Blood samples from four individuals were collected in Streck Cell-Free DNA (STRECK), EDTA, Streck Nucleic Acid (STR NA) and citrate tubes. Box plots represent the median and interquartile range, with whiskers indicating the full range. Asterisks indicate statistically significant differences between conditions. **B,** Scheme of the experimental conditions and abbreviations.

The cir-mtDNA concentrations of Cash pellets obtained following centrifugation at either 1,200 × g or 16,000 × g were comparable across all blood collection tube types. In contrast, substantial differences were observed in the plasma supernatantfractions, where cir-mtDNA concentrations in samples centrifuged at 16,000 × g (16G plasma) were markedly lower, by approximately 2000-fold, compared to those centrifuged at 1,200 × g (1,2G).

In the plasma fractions, cir-mtDNA concentrations in both the 16G and 1.2G preparations appeared to be influenced by the type of blood collection tube used. Within the 16G plasma fraction, comparable cir-mtDNA concentrations were observed in samples collected in EDTA and Streck tubes, whereas citrate tubes yielded the lowest cir-mtDNA concentrations (Figure 2 and Supplementary Figure S1).

The 1.2G plasma yielded similar results, with the highest concentrations being observed in the EDTA and Streck tubes, in a range of 1.35-5.13 ng/mL plasma (corresponding to 4.0–15.4 × 10⁸ copies/mL). Notably, these values were nearly identical when measured in the 16G pellet and in plasma obtained in 1,2G plasma. Because mitochondria are known to sediment at >7,000–10,000 x g within 10–20 minutes, these observations indicate that most mitochondria present in plasma are recovered in the 16G g pellet [^14^].

Collectively, these findings indicate that cir-mtDNA concentrations measured in the 1,2G plasma fraction may provide a reasonable surrogate measure of extracellular mitochondria (Ex-Mito). Accordingly, Ex-Mito levels can be inferred from the difference between cir-mtDNA concentrations quantified in the 1,200 × g plasma fraction and those measured in the corresponding 16,000 × g pellet fraction.

Using this approach, values ranged from 1.33-5.13 ng/mL of plasma (corresponding to 7.3-28.2 × 10⁷ genome copies per mL, median 17.8 x 10^7^) in samples collected in EDTA or Streck tubes. Assuming a range of 2–10 mitochondrial genomes per mitochondrion (4 on average), this corresponds to approximately 1.8-8.9 x 10^7^ Ex-Mito per mL of plasma, or roughly 7 -36 x 10^6^ Ex-Mito per mL of whole blood.

Given that plasma storage routinely necessitate sample freezing, we investigated its effect. Introducing a freezing step after the 1,200 x g centrifugation step resulted in (i) similar cir-mtDNA concentrations in the 1,2G plasma fraction; (ii) a substantial increase (approximately one order of magnitude) in cir-mtDNA detected in the 16G plasma fraction; and (iii) no significant change in the pellet fractions. Overall, this freezing step resulted in the release of approximately 0.3% and 0.1% of total cir-mtDNA in EDTA and Streck tubes, respectively. These observations suggest that only a very small fraction of extracellular mitochondria (Ex-Mito) could be damaged after freezing. Thus, freezing may lead to the release of mtDNA, mitochondrial nucleoids, or mitochondrial debris containing DNA.

### Microscopy analysis of circulating extracellular mitochondria

Fluorescence microscopy using MitoTracker^TM^ Deep Red and CellMask^TM^ Green plasma membrane overlay stains revealed discrete red puncta (0.2-1 µm) in 16G pellets obtained from whole blood without platelet activation (see Materials and Methods) of two healthy individuals consistent with individual mitochondria (Figure 3 A,B; white arrows) indicating that Ex-Mito freely circulate in blood independent of any vehicle.

**Figure 3:**
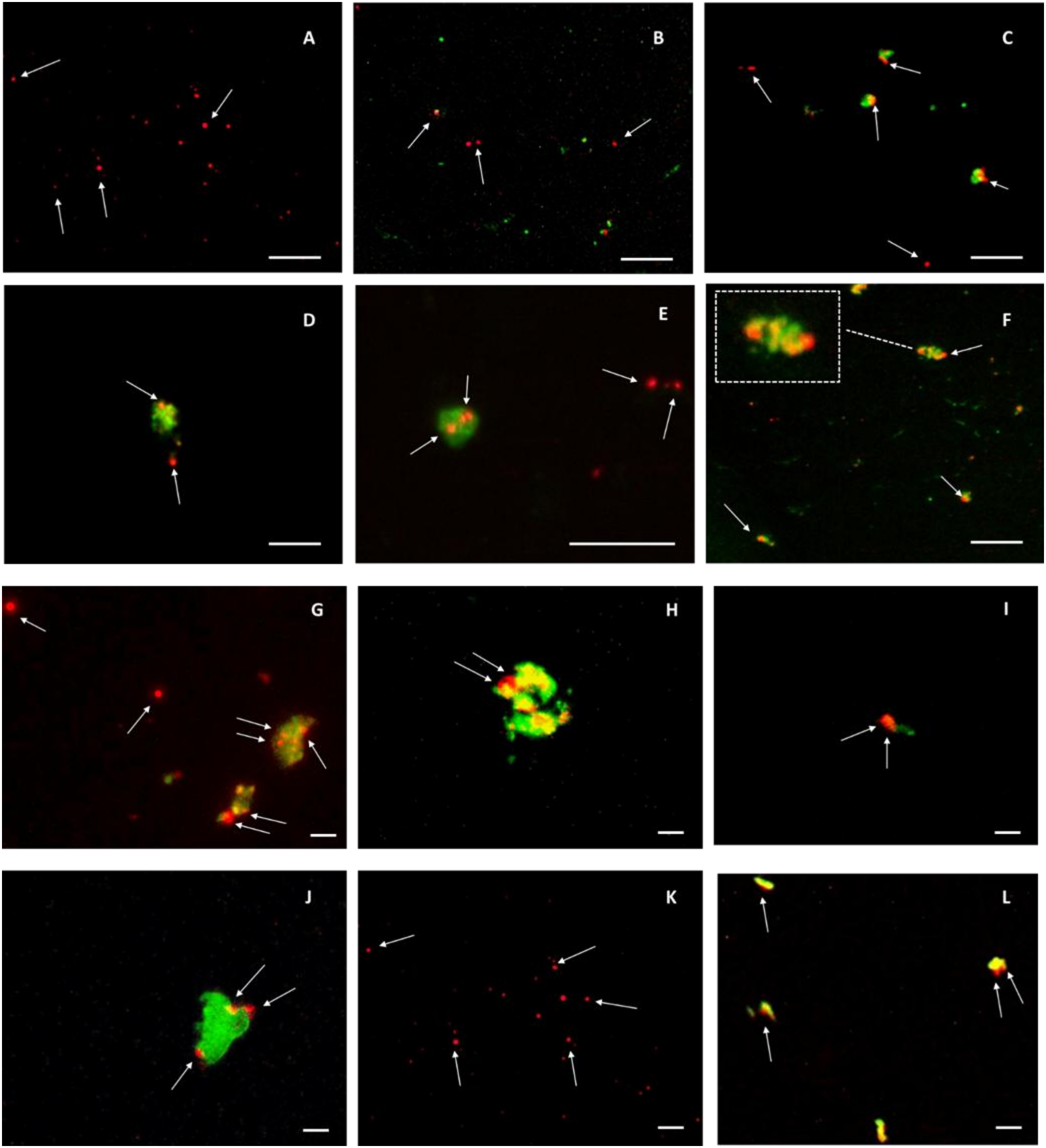
Fluorescence microscopy images showing Ex-Mito from 16 G pellets from healthy individuals. **A-F**, 16G pellets (Materials and Methods) from blood from healthy individuals (HI) prepared without platelet activation stained with MitoTracker^TM^ Deep Red with CellMask^TM^ Green. **G-L**, platelet poor plasma (Materials and Methods) from HI stained by a combination of MitoTracker^TM^ Deep Red with AmyTracker **(G and I)** or ThT **(H, J-L). A, C, D** and **E** correspond from the same HI. **B** and **F** from two others. **G** and **H,** as well as **I** and **J** derived from the same HI; **K and L** from two others. White arrows show Ex-Mito**. A-L,** scale bar: 5 µm. Insert of **F**, scale bar: 2 µm;

In Figure 3 C-F, we observed CellMask^TM^ green stained structures associated with Ex-Mito in platelet poor plasma (Materials and Methods) which suggests that these Ex-Mito associate with EVs of various sizes (0.3-5 µm). Previous studies demonstrated the presence of fibrin amyloid deposits (microclots) in healthy participants, with significantly elevated levels reported in Long COVID cohorts [^15^]. We therefore assessed the association of Ex-Mito with microclots via co-staining using MitoTracker^TM^ Deep Red in combination with Thioflavin T (ThT, Figure 3H, J-L) or AmyTracker 520 in plasma samples centrifuged at 3,000 x g (platelet-poor plasma, see Materials and Methods) (Figure 3 K and I). Ex-mitos were found to co-localize with microclots in samples from HI participants, (Figure 3G-L).

In addition, Ex-Mito were observed in the vicinity of platelet membrane stained with pink CD62 PE (Figure 4A, white arrow). Ex-Mito (white arrows) were also found to be structurally associated with DNA in blood, as demonstrated by buffy coat labeling with a combination of Hoechst, Mitotracker^TM^ Deep Red, and CD62P PE (Figure 4 B and C). Figure 4C represent image from supernatant of isolated neutrophils which were activated with the Spike protein showing clearly larger aggregate associating Ex-Mito and circulating high molecular weight DNA. Figure 4 D-K show Mitotracker Deep Red staining (D and H), Hoechst staining (E and I), merge (F and J) and enlargement from F and J of plasma 1.2G. Colocalization of Mitotracker Deep Red and Hoechst shows physical association between Ex-Mito and circulating DNA fibers.

**Figure 4:**
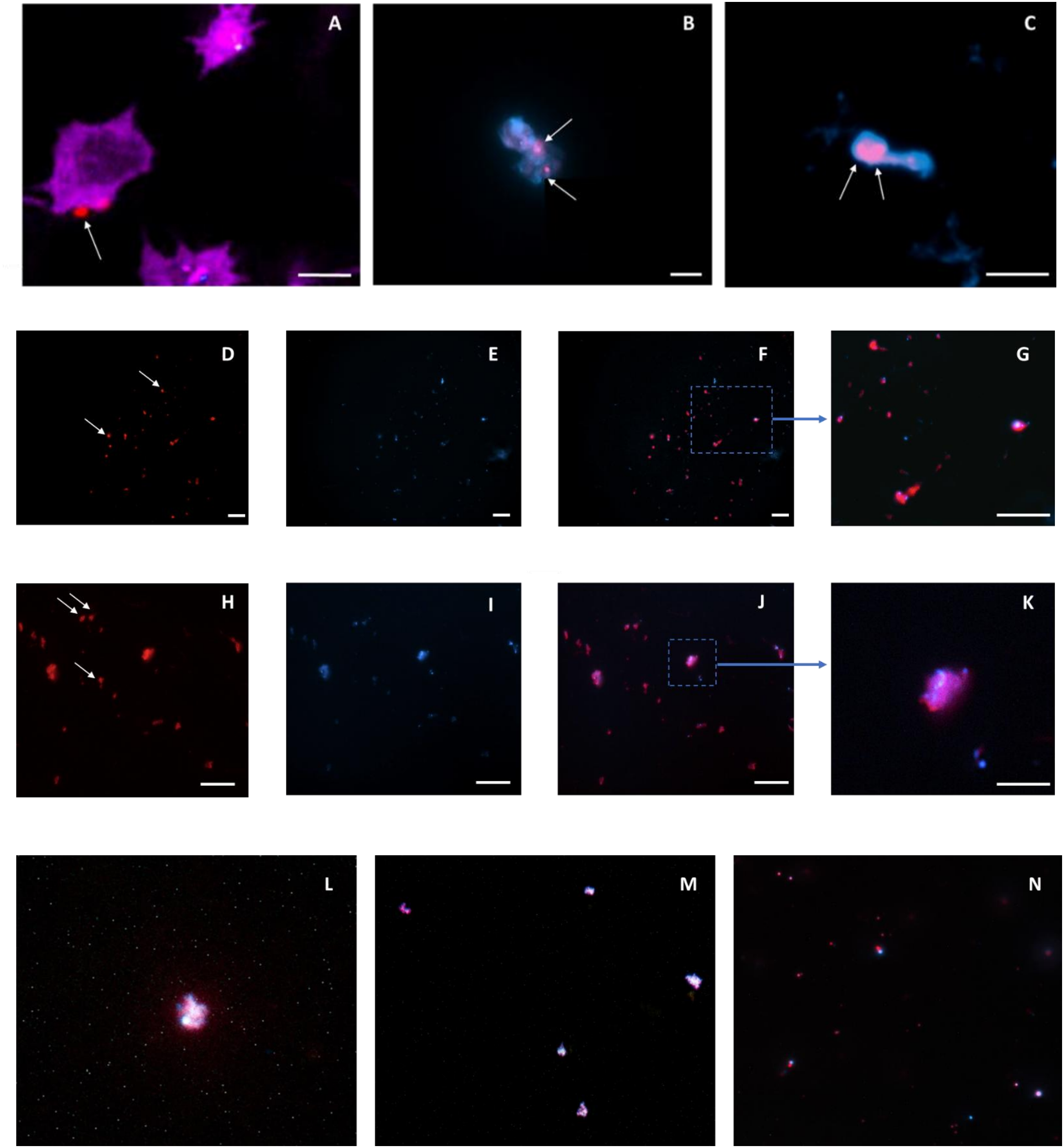
Fluorescence microscopy images from blood derived samples. **A**, micrograph of platelets from the buffy coat from blood sample from one healthy individual stained with Hoechst (blue), CD62P PE (pink) and MitoTracker^TM^ Deep Red (red). Figure **B and C**, milieu obtained following neutrophils isolated from whole blood via density gradient centrifugation from blood (Materials and Methods) of a healthy individual stained with Hoechst and MitoTracker^TM^ Deep Red. **A, B and C,** three different HI. **C** represents an image from supernatant of isolated neutrophils which were activated with the Spike protein (Materials & Methods section). **D-K** show Mitotracker^TM^ Deep Red staining (**D and H**), Hoechst staining (**E and I**), merge (**F and J**) and enlargement from **F and J** from plasma 1.2G. **L-N,** merge images of MPO antibody and SYTO^TM^ Deep red nucleic acid staining showing colocalization of MPO and DNA in circulating objects. White arrows show Ex-Mito**. D-F** and **H-J**, scale bar: 10 µm; **C, G** and **K,** scale bar: 5 µm.

Merge images of MPO antibody and SYTO^TM^ Deep Red Nucleic Acid Stain staining (Figure 4L-N) showed colocalization of MPO and DNA in circulating objects, suggesting a NET origin of circulating DNA fibers.

A potential limitation of ex vivo plasma analysis is that microclot formation could be influenced by blood collection or processing. However, sodium citrate immediately prevents thrombin-mediated fibrin generation, and our observations indicate that the predominant microclots originate from and seed on prothrombotic platelet debris, with prominent seeding also associated with NETs. Moreover, identical sample processing revealed clear differences between patients and controls. We deliberately avoid post-collection stabilizing agents, as these could alter microclot amyloidogenicity or the integrity of receptors on cellular debris. Nevertheless, a minor pre-analytical contribution cannot be entirely excluded. Future studies could evaluate CTAD tubes, which contain citrate plus theophylline, adenosine, and dipyridamole and may further suppress ex vivo platelet and neutrophil activation while avoiding the introduction of stabilizers after blood collection.

Scanning Transmission electron microscopy (STEM) revealed a heterogeneous population of particles in 16G pellet fractions obtained from three healthy individuals prepared without platelet activation (Figure 5). Most particles consisted of uni- or multilamellar vesicles displaying variable sizes and electron densities (black arrows, Figure 5 A and D-E). We also observed electron-dense structures which displayed canonical mitochondrial ultrastructural features, including double membranes and cristae-like internal membranes of ranging in size from 0.3-0.7 µm (white arrows, Figure 5 A-F). In addition, both large and small vesicular structures (ranging from 0.5 to 5 µm) encapsulating mitochondria-like particles were observed (Figure 5B and D-E), consistent with extracellular vesicle-encapsulated mitochondria (EV-exMito).

**Figure 5:**
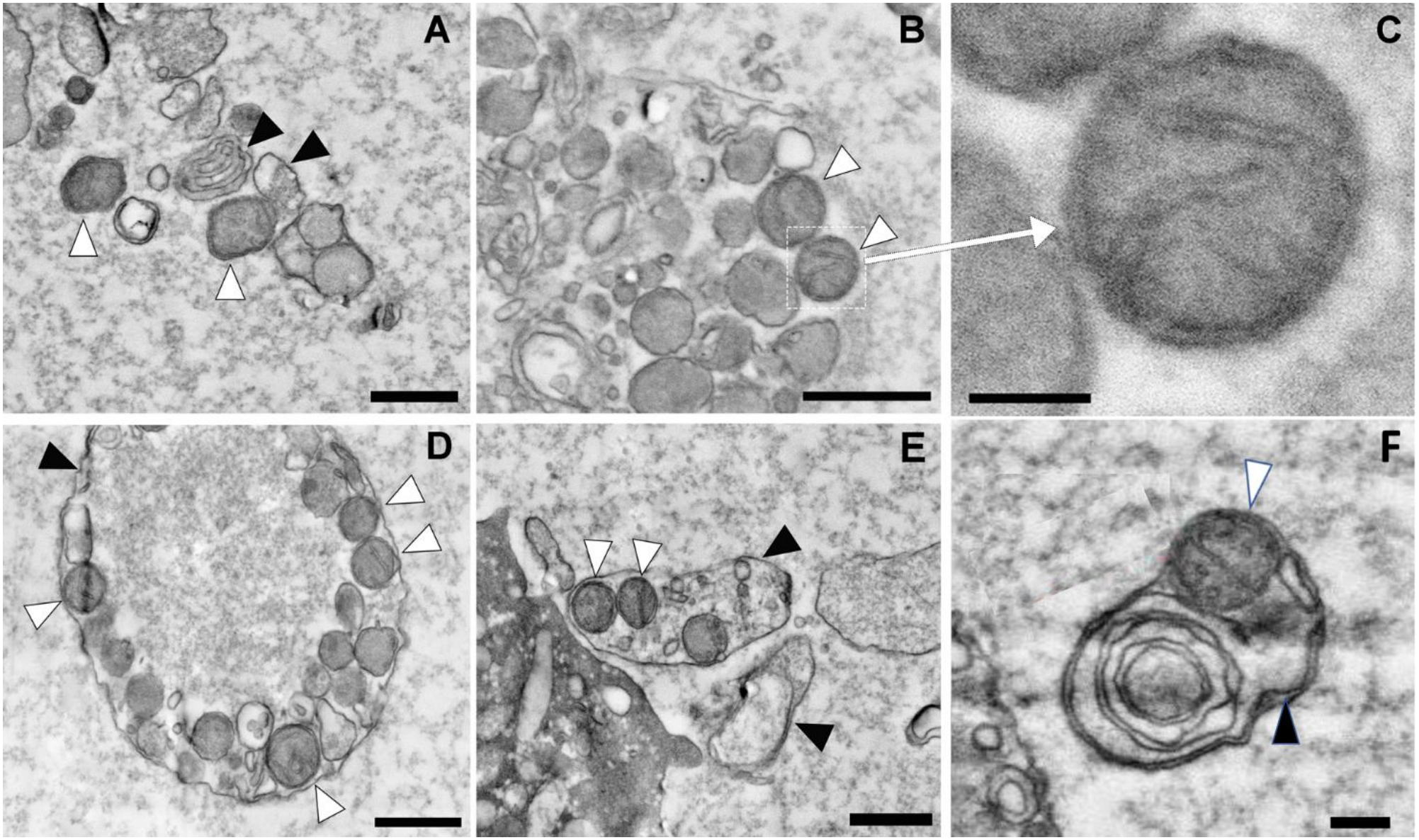
STEM analysis. Ex-Mito isolated from plasma pellets from healthy individuals (**A-F**) were prepared without platelet activation. Mitochondria showing double membranes and cristae-like internal membranes are clearly observable either extracellularly **(A-C and F)** or encapsulated in extracellular vesicles **(D and E)**. **C**, enlargement of mitochondria seen in Figure **B**. White arrows, mitochondria-like structures; black arrows, multi- or uni-lamellar vesicles. Scale bars: **A, B and D-E:** 500 nm and **C** and **F**: 100 nm.

### Exploratory study of the Nanopore size profiling of cir-mtDNA from healthy and cancer individuals

We performed Nanopore sequencing on 16G plasma pellets obtained from seven healthy individuals and ten cancer patients. The resulting size profiles of cir-mtDNA are shown in Figure 6 A-C.

**Figure 6:**
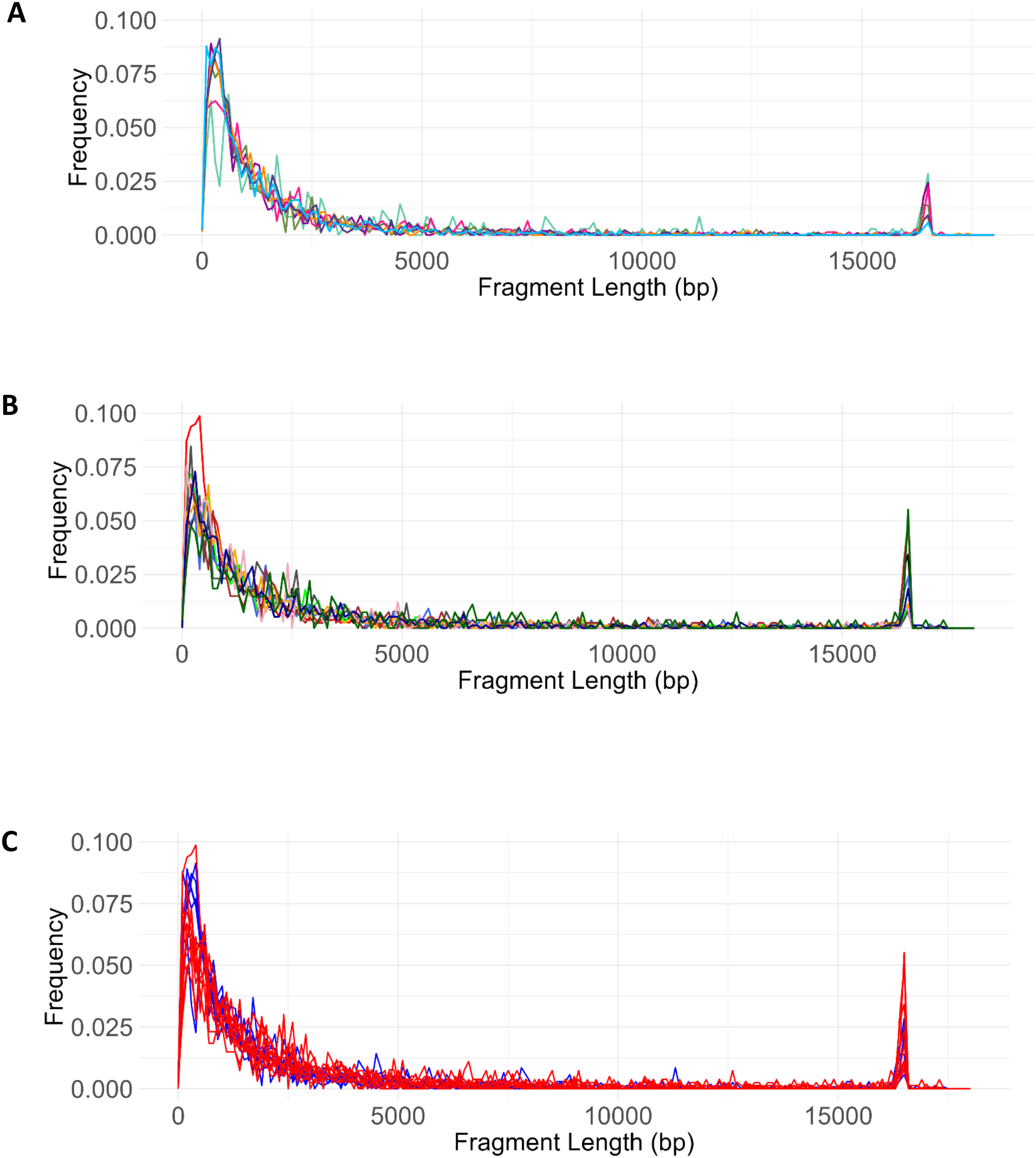
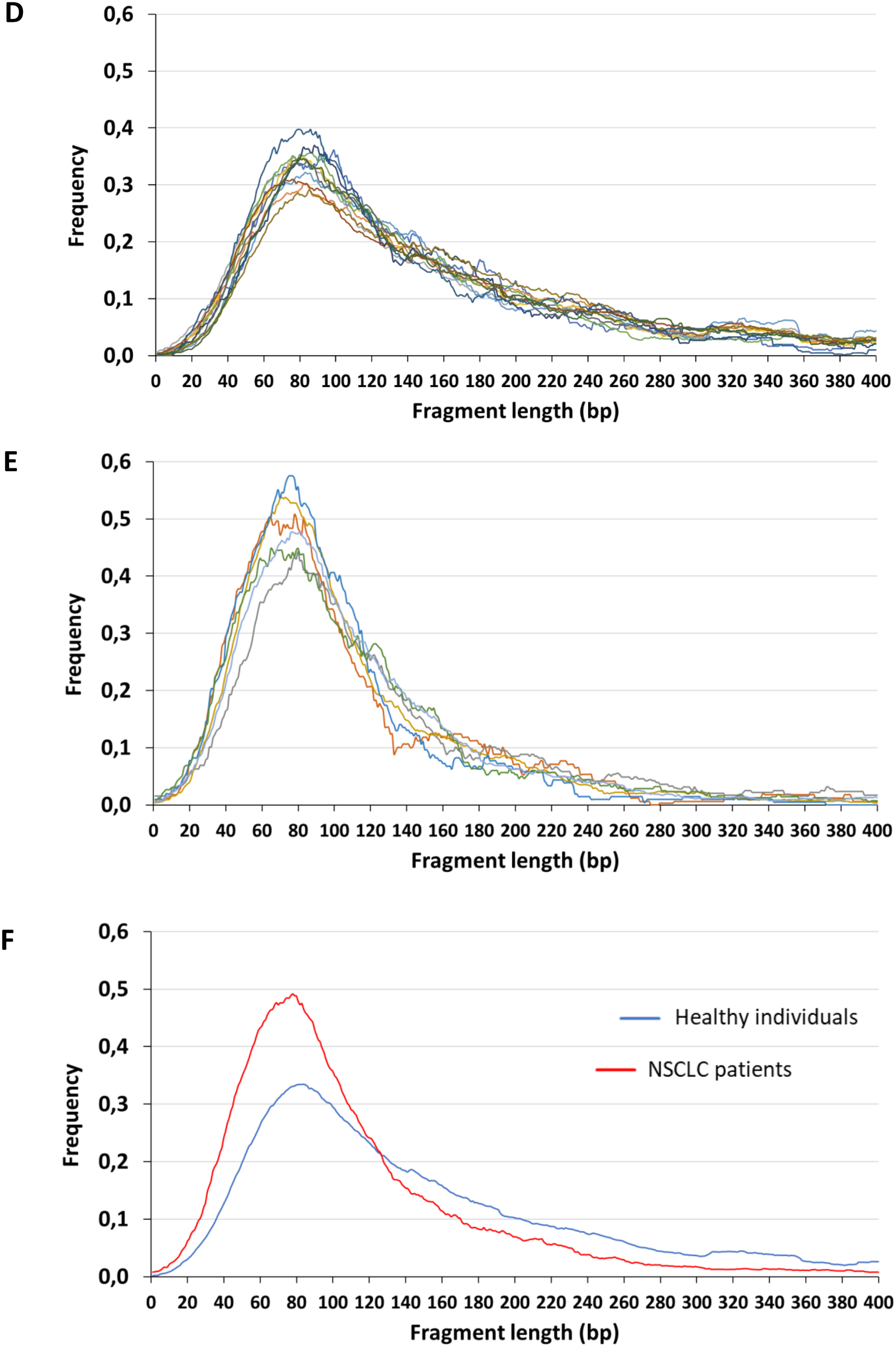
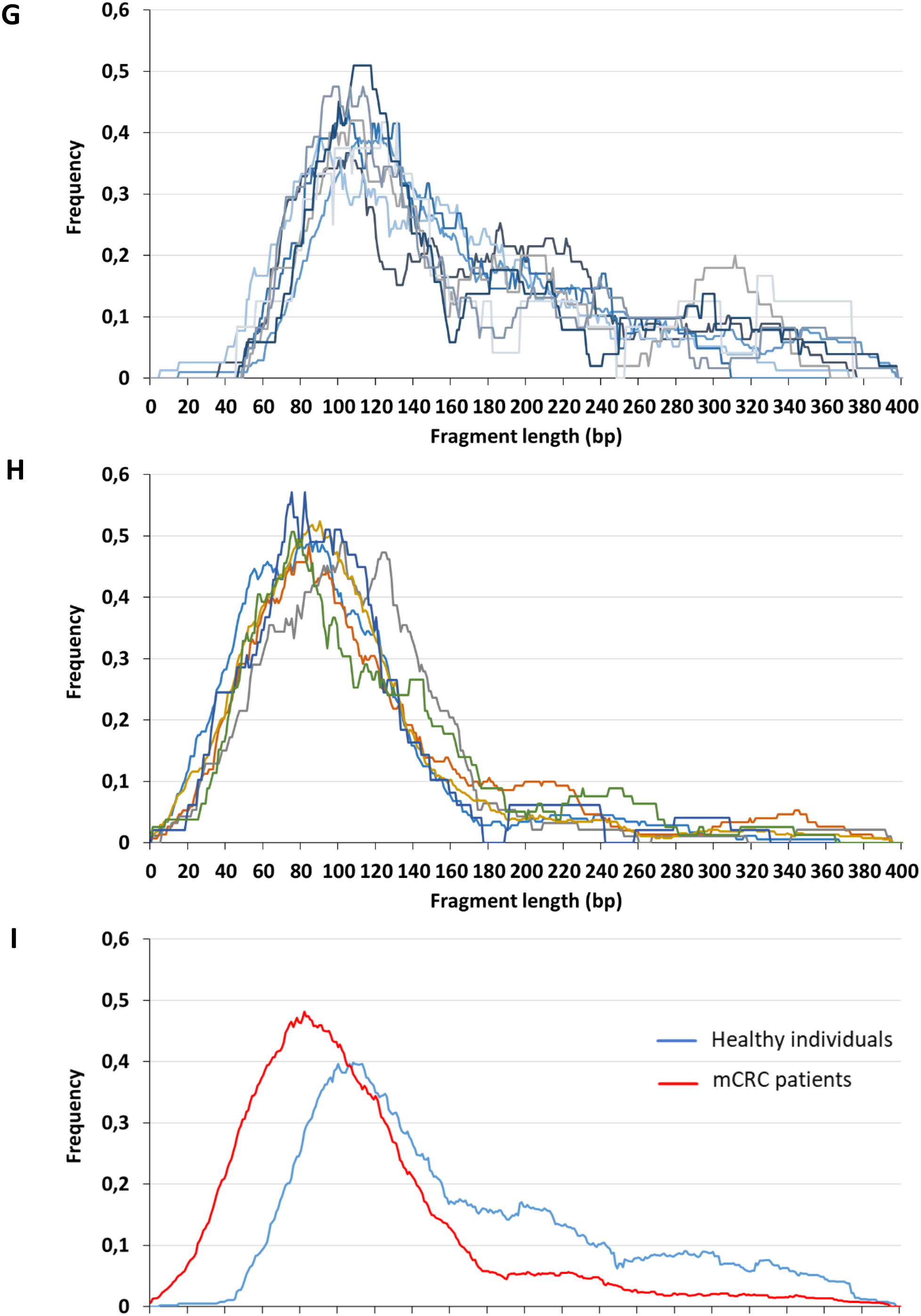
Comparison of the size profile of mtDNA fragments from healthy and NSCLC individuals as determined by Nanopore sequencing (A-C) and sWGS illumina sequencing (D-I). mtDNA was extracted from the 1,2G plasma PPP pellet from seven healthy individuals (A) or ten NSCLC patients (B). C, merge of the size profiles of HI (blue) and NSCLC patients (red). D, size profile from 12 HI; E, size profile from 6 NSCLC; F, median of the 12 HI (blue curve) and of the 6 NSCLC patients (red curve); G, size profile from 8 HI; H, size profile from 6 mCRC patients; and I, median curves of the 8 HI (blue curve) and of mCRC patients (red curve) (red curve).

Overall, the profiles were highly similar across all samples, and were characterized by:

1. strongly overlapping curves
2. a distinct and narrow peak around 16–17 kb, and
3. a progressive increase in fragment frequency with decreasing fragment size, particularly below 1 kb.

As illustrated in Figure 6 ABC, the profiles displayed a dominant monomodal population centered at 16–17 kb, very low or negligible frequencies of DNA fragments between 4–16 kb, and a gradual increase in the number of fragments as their size reduces downwards from 4 kb, across all samples. These findings confirm previously made on healthy individuals (Figure 1), including the consistent detection of the full-length mitochondrial genome and the presence of smaller DNA fragments extending to very short lengths.

Although the overall shape of the cir-mtDNA size profiles from the 16G pellets was similar across all samples, the frequency of the 16–17 kb peak was markedly higher in cancer patients (0.055 vs 0.027, median frequency at the peak). However, there is no statistical difference (P=0.52).

### Exploratory study of shallow whole-genome sequencing size profiling of cir-mtDNA from healthy and cancer individuals

Although short circulating mitochondrial DNA (Fcir-mtDNA) fragments account for only a small fraction by mass, their quantity was significant and therefore warranted further investigation. We performed two sets of shallow whole-genome sequencing (sWGS), to compare the size profiles of the Fcir-mtDNA of twelve healthy individuals and six patients with stage I–III non-small cell lung cancer (NSCLC; Figure 6 D-F). SWGS enables precise fragment analysis below about 1 kb.

We examined by sWGS the 16G plasma DNA extracts from the six NSCLC patient blood samples which were among those previously examined using Nanopore sequencing (Figure 6 A-C). Fragment size profiles were highly homogeneous within each group. In healthy individuals, the distribution showed a dominant peak centered at about 85 bp, followed by a gradual decline up to ∼400 bp. By contrast, NSCLC patients exhibited a shift toward shorter fragment sizes, with a monomodal peak at about 78 bp and a sharper decrease in frequency beyond ∼190 bp (Figure 6 D-F). Similar patterns were observed in mCRC patients and HI (eight healthy individuals and six mCRC patients; Figure 6 G-I). Median curves revealed consistent differences between healthy and cancer groups (NSCLC and mCRC), characterized by: (i) a 10–20 bp shift of the modal peak toward shorter fragment sizes; and (ii) a more rapid decline in fragment frequency beyond the peak, in cancer samples.

Overall, while our observations confirm that highly fragmented mitochondrial DNA is rare in the bloodsteam, it also identifies the detectable presence of a specific population around 80 bp.

### Exploratory study on cir-mtDNA and Ex-Mito from healthy and cancer individuals

Table S1 and Figure 7 A-F summarizes the concentrations of mitochondrial and nuclear DNA measured in both the 16G pellet (A-C and G) and 16G plasma (D-F and H) fractions from HI (n=7) and patients with NSCLC (n=10).

**Figure 7:**
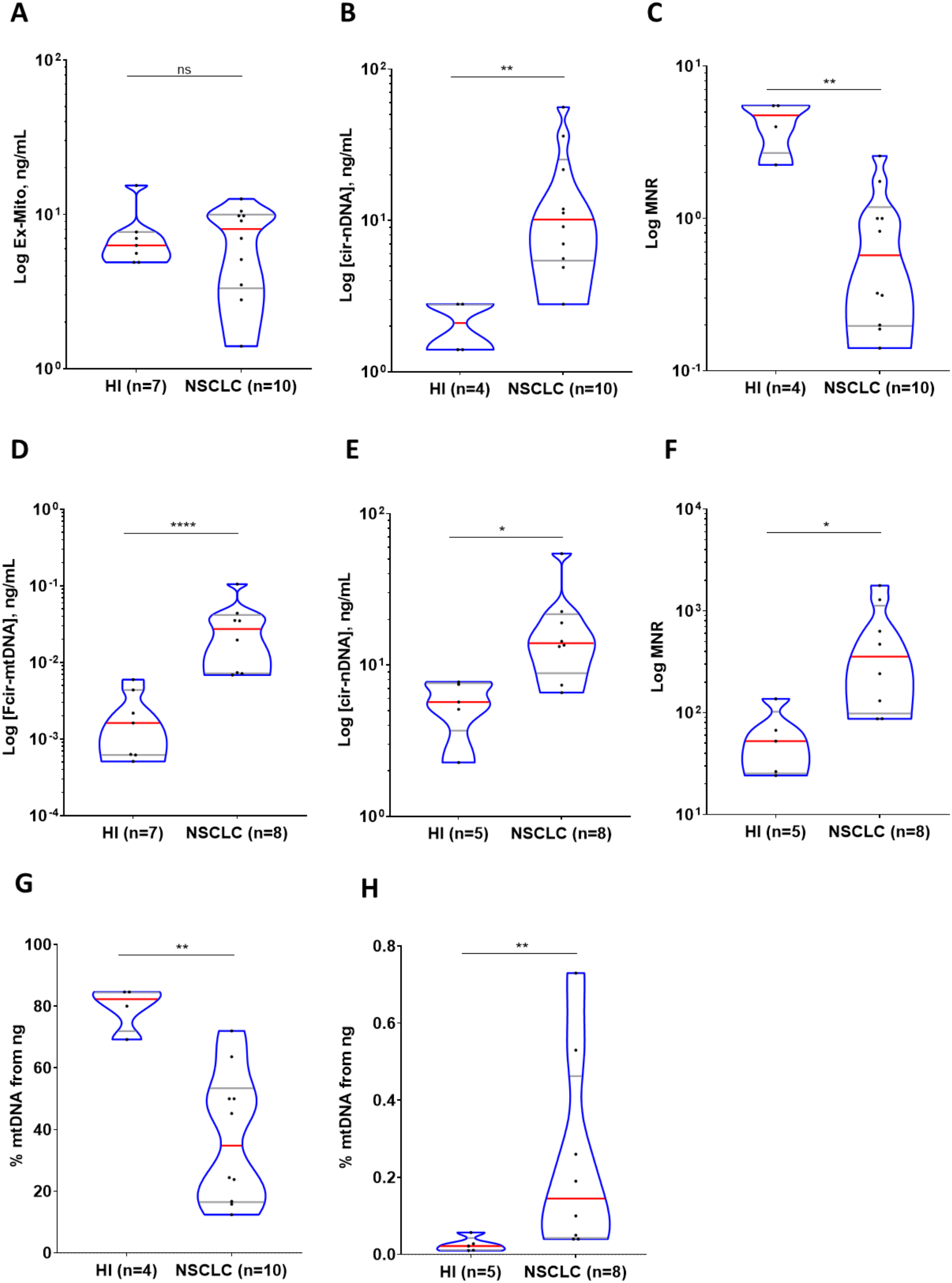
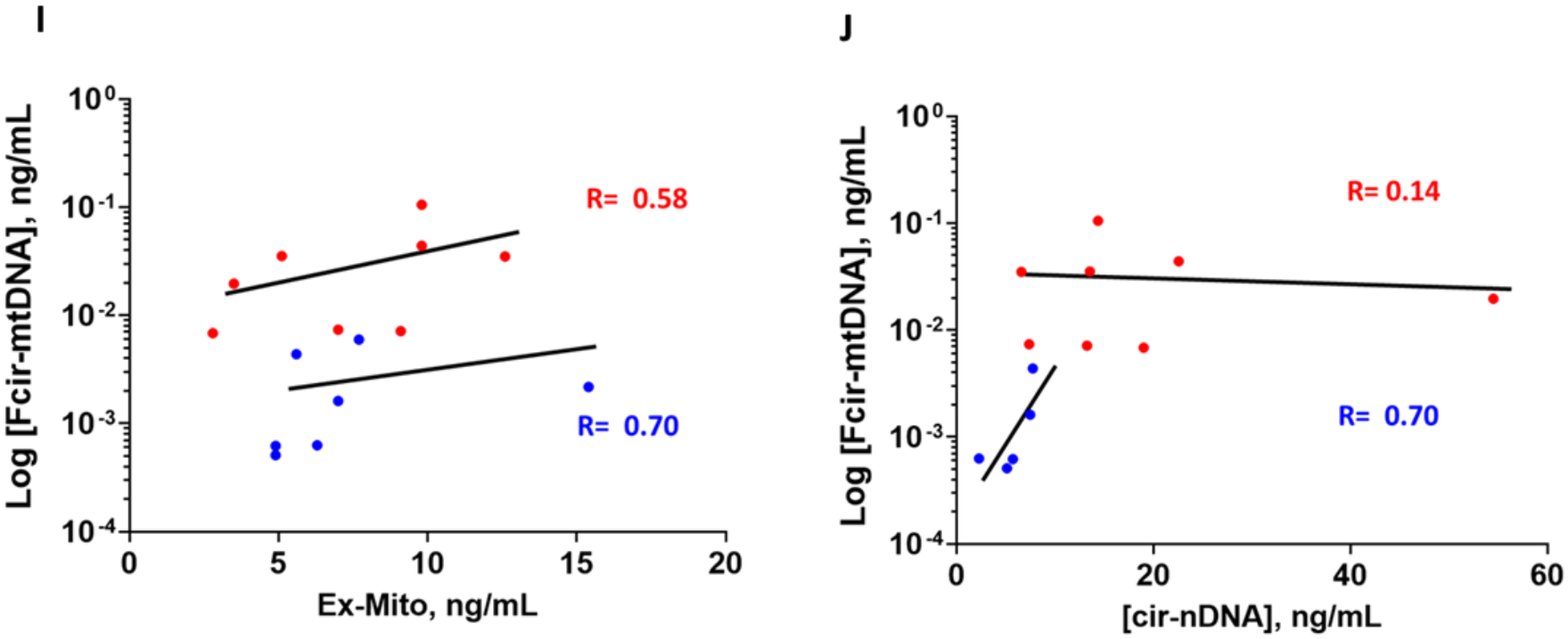
Comparison of the respective concentration of Ex-Mito, Fcir-mtDNA and cir-nDNA. Blood of seven HI and ten NSCLC individuals were examined. **A-C,** violin representation of concentration values in 16G pellets. **D-F,** violin representation of concentration values in 16G plasma. **G and H,** proportion of detected mtDNA as expressed in percent in pellets and 16G plasma, respectively. Comparison of the regression curves obtained with concentration values of HI (blue) and NSCLC (red) individuals of Ex-Mito in function of Fcir-mtDNA **(I)** and cir-nDNA **(J);** and of Fcir-mtDNA in function of cir-nDNA in 16G plasma **(J)** and in 16G pellets. Data from two NSCLC patients and two HI are missing in respect to the nDNA and mtDNA concentration values in the 16 G pellet. Accordingly, the correlation study in **I** and **L** relies on only eight patients and 5 HI.

Consistent with our previous quantitative analyses performed under different pre-analytical conditions (Figure 2), the 16G pellet was highly enriched in mtDNA in both healthy individuals and NSCLC patients. Overall, the amount of mtDNA recovered in the pellet was 3889- and 295-fold higher than that measured in 16G plasma (6.3 vs 0.00162 ng/mL in healthy individuals and 8.05 vs 0.0273 ng/mL in NSCLC patients; table S1 and Figure A-D), respectively. Likewise, for healthy individuals and NSCLC patients the mitochondrial-to-nuclear DNA ratio (MNR) increased by 21,889-fold and 300-fold, respectively, in the pellet compared with plasma (table S1 and Figure C-F).

In healthy individuals, mtDNA represented 82.3% of total circulating DNA in the pellet fraction, whereas this proportion decreased to 34.8% in NSCLC patients (table S1 and Figure 7 G). Moreover, the variability in mtDNA proportions was markedly greater in NSCLC patients (16.7-72.0%) than in healthy controls (69.2–84.6%) (Table S1 and Figure 7G). In the pellet fraction, cir-nDNA concentrations ranged from 1.4-2.8 ng/mL in HI and from 2.8-56.0 ng/mL in NSCLC patients (Table S1 and Figure 7B). In contrast, cir-mtDNA concentrations in pellets (Ex-Mito) ranged from 4.9 to 15.4 ng/mL in HI and from 1.4 to 12.6 ng/mL in NSCLC patients (Table S1 and Figure 7A). These findings indicate increased cir-nDNA levels in NSCLC patients, whereas Ex-Mito concentrations remained globally comparable between the two groups (Figure 7 A-B). In 16G plasma, Fcir-mtDNA concentrations ranged from 0.00051 to 0.00596 ng/mL and cir-nDNA concentrations from 2.3 to 7.7 ng/mL in healthy individuals. In NSCLC patients, Fcir-mtDNA ranged from 0.00069 to 0.105 ng/mL, whereas cir-nDNA ranged from 6.6 to 54.5 ng/mL (table S1 and Figure 7 D-E). Compared with healthy individuals, NSCLC patients exhibited a 1.3-fold increase in Ex-Mito concentration and a 16.9-fold increase in Fcir-mtDNA concentration (Table S1; Figure 7 D, E). Nuclear DNA concentrations were also elevated in NSCLC patients, with a 4.7-fold increase in pellets and a 2.4-fold increase in plasma. Similarly to MNR values, the proportion of mtDNA decreased 2.2-fold in pellets (82.3% vs 34.8%) but increased 9.5-fold in plasma (0.02% vs 0.19%) in NSCLC patients (Figure 7 G,H).

Interestingly, Ex-Mito concentrations positively correlated with Fcir-mtDNA levels in both healthy individuals and NSCLC patients (R = 0.70 and R = 0.58, respectively; Figure 7I). Correlation analyses further revealed distinct patterns to the comparison of healthy individuals and NSCLC patients. In healthy individuals, Fcir-mtDNA concentrations showed a strong positive association with cir-nDNA levels in 16G plasma (R = 0.70) but not with cir-nDNA levels in the 16G pellet fraction (R = -0.89; Figure 7 J). These associations were absent or markedly weaker in NSCLC patients, both in 16G plasma (R = 0.14) and in 16G pellets (R = 0.28) (Figure 7I-J). Together, these data support an association between Fcir-mtDNA concentrations and both Ex-Mito and cir-nDNA in healthy individuals, but not with cir-nDNA in NSCLC patients.

Overall, these results demonstrate: (1) significantly higher levels of cir-nDNA in the pellet fraction of NSCLC patients compared with healthy individuals, despite relatively similar Ex-Mito concentrations; and (2) significantly elevated levels of both cir-nDNA (P = 0.0186) and Fcir-mtDNA (P = 0.0003) in the plasma of NSCLC patients (Figure 7D-E). Accordingly, MNR values displayed opposite trends between compartments, being significantly lower in 16G pellets (P = 0.0140) but higher in 16G plasma in NSCLC patients as compared to HI (Figure 7 C,F).

## Discussion

This study builds on our previous work on the origins of circulating DNA, which enabled us to identify the presence of free circulating and functional mitochondria in blood [^1^]. This discovery marked a major breakthrough, identifying a new component of the blood stream. Our initial observations indicated that cir-mtDNA, as measured by qPCR, is poorly fragmented [^16^], unlike cir-nDNA. While shallow whole-genome sequencing (sWGS), constrained by a 1kb fragment size threshold, identified only minimal levels of cir-mtDNA, qPCR, unhindered by this limitation, demonstrated that cir-mtDNA can represent a substantial fraction of total circulating DNA. That fraction was approximately 5-30% and 0.05% in plasma prepared without platelet activation or none, respectively [^14^]. Ex-Mito were detected using long-range multiplex qPCR systems, flow cytometry (FACS), western blot, fluorescence microscopy, and scanning transmission electron microscopy [^1^], and their physical characteristics were then examined using multiple complementary approaches from the plasma of healthy individuals and cancer patients. Together, these independent methods consistently and unequivocally demonstrated the presence of Ex-Mito in human plasma [^1^]. This pioneering observation was subsequently confirmed by other groups [^7–9^] . Given that this observation could have important physiological and medical implications, in this study we conducted a direct demonstration of the extracellular presence in blood of mitochondrial full-length genome, more in-depth characterization of the structural features of Ex-Mito, their interactions with blood components, and the clinical aspects of their quantitative detection. In addition, we conducted an exploratory analysis to evaluate their potential as detectable biomarkers, particularly in cancer patients.

### Confirmation of the presence of Ex-Mito in blood

The results obtained from Nanopore sequencing, fluorescence microscopy, and STEM unequivocally confirm the presence of free mitochondria in the bloodstream. While fluorescence microscopy and STEM analyses have been used for this purpose previously, our study was the first to employ Nanopore sequencing [^17^] to this end. While the WGS technology is only capable of analysing DNA fragment size profiles of less than approximately 1000 bp, Nanopore sequencing allows the analysis of much longer fragments, making it possible to map the entire mitochondrial genome and to confirm the presence of structurally intact mitochondria. This technology also makes it possible to detect fragments shorter than 3000 bp, which may represent fragmented mitochondrial DNA. Resulting from mitochondrial degradation, these fragments may be associated with mitochondrial debris/membranes. Thus, we may consider that cir-mtDNA is either unfragmented when circulating in mitochondria (Ex-Mito as free or encapsulated in EVs) or very fragmented (Fcir-mtDNA) as observed here. Taken together, these findings highlight the strong utility of Nanopore sequencing in this context, given that the same sample and workflow can additionally support the detection of clinically relevant genetic and epigenetic alterations, including those associated with cancer.

### Ex-Mito quantification in blood

By integrating Nanopore sequencing and shallow whole-genome sequencing (sWGS) into the characterization of cir-mtDNA, together with qPCR quantification, we were able to distinguish and measured the two principal forms of mtDNA in the bloodstream: extracellular mitochondria (Ex-Mito) and fragmented circulating mtDNA (Fcir-mtDNA). One of our key finding was that the vast majority of cir-mtDNA in plasma prepared by low-speed centrifugation originates from Ex-Mito. Nearly all Ex-Mito were recovered in the 16G pellet, in which the full-length mitochondrial genome was readily detected, with very few mtDNA fragments being observed in the 4–16 kb range or above 17 kb. In contrast, 16G plasma, was found to contain less than 0.01% of total mtDNA of which no structurally intact mitochondria, and exclusively highly fragmented cir-mtDNA (Fcir-mtDNA), as revealed by sWGS. These observations indicate that Ex-Mito levels can be accurately estimated by calculating the difference between cir-mtDNA measured in 1.2G plasma and that measured in 16G plasma. Alternatively, the total amount of cir-mtDNA measured by qPCR in low-speed plasma provides a near-direct approximation of Ex-Mito abundance (Ex-Mito). Conversely, analyses performed on plasma prepared with using higher centrifugation speeds (>6,000 x g) predominantly allows to detect fragmented circulating mtDNA (Fcir-mtDNA). Therefore, to accurately quantify circulating free mitochondria in blood, measurements should be performed either in plasma prepared at low speeds (<1,500 x g) or in pellets obtained at higher speeds (at least >6,000 x g, and preferentially >10,000 x g), using pre-analytical conditions that minimize platelet activation.

As previously reported [^18^], platelet activation during blood collection and plasma preparation triggers significant *in vitro* release of mitochondria from platelets, leading to marked differences in the quantification of extracellular mitochondria and of fragmented mitochondrial DNA (99.99% vs 75.6%, and 0.01% vs 24.4%, with versus without platelet activation, respectively). The amount of mtDNA detected under uncontrolled platelet activation during pre-analytics appears 67-fold higher (382.9 x10^6^ vs 5.6 x 10^6^ genome copies/mL plasma) highlighting the strong impact of platelet activation [^18^]. Similar levels of Ex-Mito in plasma prepared without precluding platelet activation were found in this study (1.8-8.9 x 10^7^ genome copies/mL plasma) as well as in studies performed previously both by ourselves (38 x 10^7^, [^18^]) and by others (1.1-5.6 x 10^7^, [^14^]), suggesting a rather moderate variation of *in vitro* Ex-Mito release from platelets when the same plasma procedure is used.

Irrespective of the procedure used, Ex-Mito remains predominant among total extracellular circulating cir-mtDNA. Therefore, the preparation of plasma by protocols that prevent platelet activation [^18^] is critical if there is to be an accurate assessment of both Ex-Mito concentrations and Fcir-mtDNA resulting from mitochondrial alteration and/or degradation in blood or macrophages. Accordingly, the form of cir-mtDNA, whether whole genome or fragmented DNA, recovered in plasma samples, be it whole genome or fragmented DNA, depends on the plasma preparation protocol (high- versus low-speed centrifugation), whereas their respective quantities are strongly influenced by post-blood collection conditions.

### Ex-Mito structural features in blood

Fluorescence microscopy and ultrastructural analyses from plasma and 16G pellets obtained with or without platelet activation, further substantiate the existence of Ex-Mito as morphologically intact organelles within the circulation. Analysis by STEM revealed rounded mitochondria with preserved membranes, present both as free organelles and encapsulated within EVs. More than merely confirming the findings of earlier studies which described extracellular mitochondria, our study significantly exceeds them in demonstrating their structural heterogeneity and vesicle-associated forms in human plasma [^1,19^]. The co-existence of free and vesicle-encapsulated mitochondria suggests multiple mechanisms of release or stabilization, which may reflect distinct cellular origins or physiological contexts for each these mechanism. Whether encapsulated within EVs (mostly unilamellar vesicles) or free particles, Ex-Mito appeared small and rounded. This morphology may reflect its adaptation to the extracellular blood environment or may result from mitochondrial fission or release by stressed cells. Notably, pairs of closely associated Ex-Mito (‘twins’) were frequently observed, a phenomenon which could be consistent with a fission process.

Our study tended to demonstrate that, under platelet inactivation conditions, a substantial proportion, (50-75 %) of mitochondria are encapsulated within small and large EVs (principally unilamellar). While these observations remain exploratory and warrant validation in larger cohorts, the presence of EV–associated mitochondria (EV-ex-Mito) is, nonetheless, highly significant, and may vary according to physio-pathological conditions, thereby offering potential diagnostic utility [^20,21^].

### Ex-Mito mechanisms of release

Extracellular mitochondrial release is a widespread phenomenon observed across diverse cell types and is induced by cellular activation, stress, or injury, with functions ranging from immune signaling to tissue repair [^2,20–27^]. Mitochondria can be released through EVs, direct extrusion, or tunneling nanotubes, and their structure and molecular content may vary according to the cellular source and release mechanism [^2,11,23,26,28–32^] (Figure 8).

**Figure 8:**
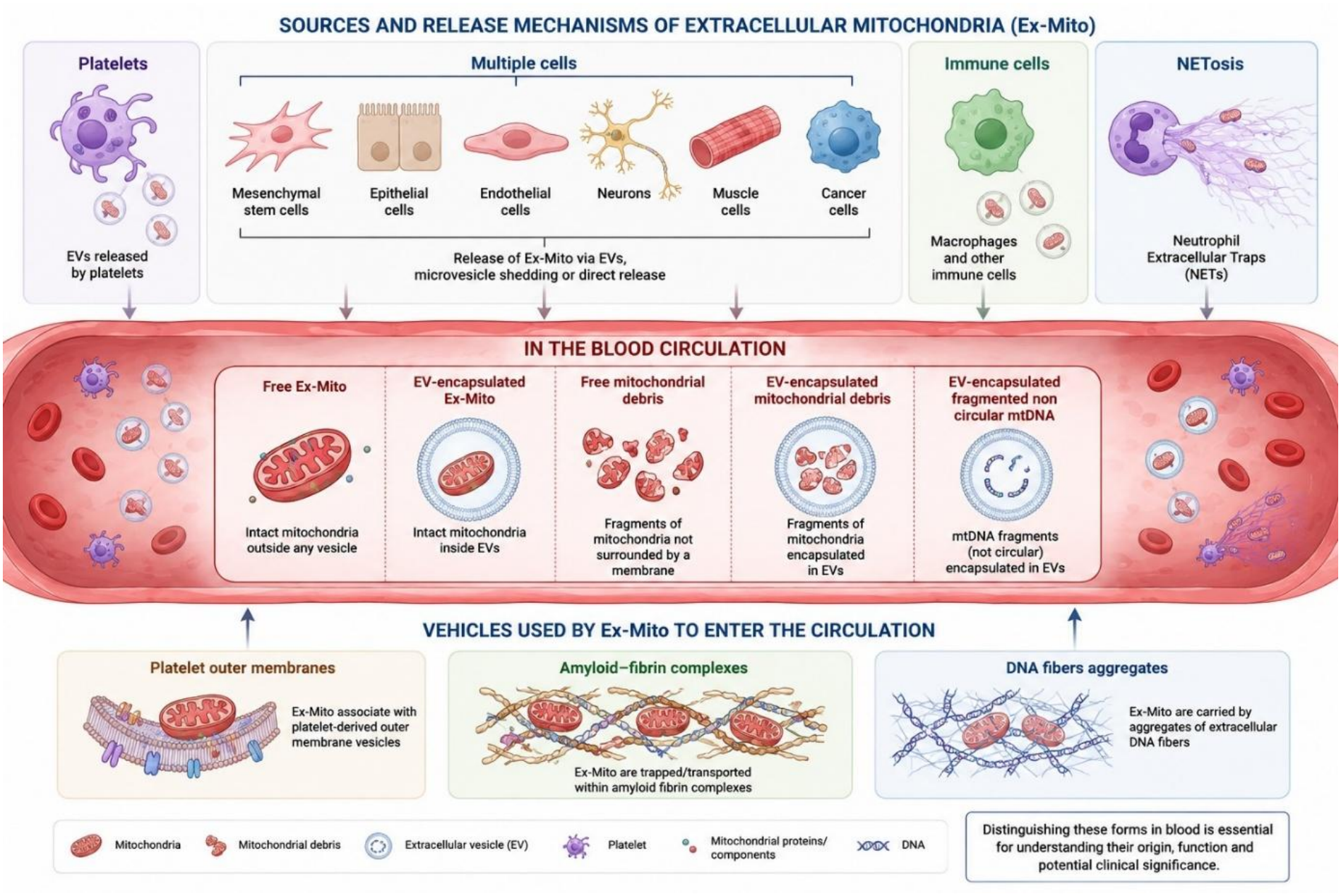
Mechanisms of release and different forms of mitochondria derived entities circulating in blood. Illustration of the various mechanisms of release and sources/cell types as previously described and the various mitochondrial components and associated Ex-Mito vehicles circulating in blood as described in this study.

### Misinterpretation and discrepancies in the literature

Previous studies which relied on qPCR-based detection of circulating mtDNA from plasma prepared using conventional low-speed centrifugation (<1,500 ×g), were generally presented themselves as assessing “circulating mitochondrial DNA” or “cell-free mitochondrial DNA” [^33–36^], whereas in fact they tended to measure the abundance of Ex-Mito. Nevertheless, the links to pathological or physiological states that they have identified may retain validity from a biomarker perspective. It is therefore essential to re-interpret their results in light of Ex-Mito biology, in order to define those findings more precisely and fully exploit their diagnostic potential.

Only a limited number of studies have used the term “detected circulating mtDNA” appropriately [^1,14,18,37–40^] . Indeed, our own previous studies [^1,14,18^], as well as those by Briggs et al [^39^], Kanai [^37^] et al, Leger et al [^38^] and Dasgupta et al [^40^] are, to date, the only studies to date that appropriately combine an assessment of Ex-Mito with a protocol for preparing platelet-inhibiting plasma, thereby permitting accurate estimation of their abundance in the blood [^10,14,18^] . Other researchers have used protocols involving a two-step centrifugation process producing plasma sample free of mitochondrial particles, and which thus contained only fragmented mtDNA (F-mtDNA). These latter studies have demonstrated the potential of F-mtDNA as a biomarker for certain diseases [^41–46^].

In light of our findings, the scope of research can now be expanded beyond the question raised by Dr. Picard [^47^] *“What are we counting?”*. Indeed, rigorous control and transparent reporting of pre-analytical conditions must now be considered essential. In particular, any study investigating Ex-Mito, EV-associated Ex-Mito, or Fcir-mtDNA should mandatorily include an explicit statement indicating whether procedures to prevent *in vitro* platelet activation were implemented.

### Biological roles of Ex-Mito

Our observation, especially Ex-Mito characterization, are of importance in regards to the study of the biological role of Ex-Mito. Ex-Mito are emerging as biologically active extracellular organelles rather than passive byproducts, potentially serving as an alternative mitochondrial quality-control mechanism and mediating intercellular and inter-organ communication [^1,2,6,8,10,11,19,38,48–55^]. They may, at least partially, retain respiratory activity [^1^], modulate recipient-cell metabolism [^2^] and immune functions [^56,57^]—including NET formation—and act either beneficially in tissue repair and host defense or pathologically by promoting inflammation, thrombosis, and tumor progression [19,28–30,32,58].

### Therapeutic role of Ex-Mito

Ex-Mito dysregulation has been implicated in pathological conditions, supporting their potential as both biomarkers and therapeutic mediators, particularly through restoration of cellular bioenergetic capacity. Preclinical and early clinical studies, especially in cardiology and stroke, have shown encouraging results, while mitochondrial transfer-based strategies are also being explored in regenerative medicine, ageing, and as a means of therapeutically modulating mitochondrial transfer [^59–67^].

### Fragmented circulating mtDNA

Overall, these findings univocally support a model [^14^] in which circulating mtDNA exists in the blood in two main forms: either (i) largely intact when contained within Ex-Mito, whether free or encapsulated in EVs (∼75%, [^14^]); or (ii) highly fragmented, as observed for Fcir-mtDNA (∼25%, [^14^]). Using sWGS, we were able to detect Fcir-mtDNA, which constitutes the minor fraction of cir-mtDNA, as determined by qPCR. Healthy individuals showed very homogeneous size profiles with a specific pattern, with the detection of a specific population peaking around 85 bp.

Similar patterns were observed in mCRC and stage I-III NSCLC patients with reproducible differences: (i) a 10–20 bp shift from that population to shorter fragment sizes: and (ii) a more rapid decline in fragment frequency beyond the peak. Although these differences are moderate, their reproducibility across two independent cancer types and sWGS datasets points to the existence of a genuine shift in Fcir-mtDNA size distribution. This in turn suggests that the nature of circulating mtDNA fragments may differ in the presence of solid tumors, potentially reflecting altered degradation processes in blood. Significantly, these fragmentomic features may hold biomarker potential. It should also be noted that a shift towards lower fragment size was observed when examining cir-nDNA in cancer individuals [^68^].

Further research is needed to characterize the forms in which Fcir-mtDNA circulate in the blood. Unlike cir-nDNA which exhibits blood stability primarily due to its packaging within mononucleosome complexes, mtDNA is associated with nucleoids and other protein constituents and is therefore poorly protected from nuclease-mediated degradation in the bloodstream. In contrast, the presence of Fcir-mtDNA is present in the 16G plasma, encourages speculation that mtDNA may be principally encapsulated in small extracellular vesicles or exosomes or associated to larges molecules [^14^].

While less abundant than than Ex-Mito, Fcir-mtDNA may nonetheless perform biological roles and diagnostic value. Given that mitochondrial components including Fcir-mtDNA can act as damage-associated molecular patterns (DAMPs) [^10^], they are likely to be involved in inflammatory processes [^10,41^]. Several works have reported Fcir-mtDNA involvement in metabolic syndrome [^69^] and autoimmunity [^70^].

Fcir-mtDNA’s clinical potential is best highlighted by a comparison with cir-nDNA. The mitochondrial-to-nuclear ratio (MNR) has emerged as a promising indicator of cellular stress, tissue damage, and disease severity across a range of pathological conditions [^29,45,71,72^] . It is important to note, however, that MNR values derived from 16G plasma are not directly comparable to those obtained from whole blood or low-speed plasma (<6,000 × g), given that these both blood derived milieu are enriched in extracellular mitochondria, and have been frequently misinterpreted in previous studies [^73–75^] .

By contrast, cir-nDNA is mainly released during apoptotic and necrotic cell death or through suicidal NETosis, whereas cir-mtDNA is more closely associated with mitochondrial dysfunction, active cellular stress responses, and vital NETosis [^76^]. MNR data also supports the hypothesis that the mechanisms governing Fcir-mtDNA and cir-nDNA release are distinct, at least in part. We provided direct evidence that a significant portion of cir-nDNA significantly originates from neutrophils through NETosis [^77^]. This finding agrees with tissue-of-origin methylation atlas studies [78].

### Exploratory study on Ex-Mito and Fcir-mtDNA quantification in NSCLC and healthy subjects

Overall, our exploratory study indicates a moderate increase in Ex-Mito levels in patients with NSCLC, in findings consistent across both Nanopore sequencing and DNA quantification approaches (1.6-fold and 1.3-fold increases, respectively). In contrast, mitochondrial DNA (mtDNA) levels show a markedly greater elevation in 16G plasma from NSCLC patients, which is largely enriched in fragmented circulating mtDNA (Fcir-mtDNA), reaching a 16.9-fold increase in cancer patients. Given the risk of overfitting associated with the small sample size, the 16.9-fold increase in Fcir-mtDNA observed in NSCLC should be interpreted with caution. These findings should therefore be considered preliminary and require validation in larger independent cohorts before their clinical relevance can be established. In line with previous reports, in particular in CRC patients [^72^], cir-nDNA in 16G plasma also demonstrates a potential to discriminate between NSCLC patients and healthy individuals.

Although these findings should be interpreted cautiously due to the limited sample size, they suggest that Fcir-mtDNA may possess a stronger diagnostic performance than previously reported for cir-nDNA, given that the value ranges observed in NSCLC patients do not overlap with those of controls. Overall, the discriminatory potential appears very high for Fcir-mtDNA (as previously observed [^79^]), high for cir-nDNA in both 16G plasma and 16G pellets, moderate for MNR and poor to null for Ex-Mito under our experimental conditions. Although Fcir-mtDNA showed apparent strong discriminatory ability, this should be tempered by the low number of individuals examined in this study. The stage I-III NSCLC patients included in this work derived from a very large cohort from an ongoing study on the cirDNA analysis capacity in detecting the minimal residual disease and the relapse prediction (see Material and Methods sction). Consequently, we plan, among other, to further delineate cir-mtDNA potential towards this goal.

Since the initial demonstration of the presence of free mitochondria in the bloodstream [^1^], several studies have explored the diagnostic potential of Ex-Mito quantification. However, our findings differ from previous reports which link circulating mtDNA—often corresponding to Ex-Mito—to cancer prognosis and treatment response. Ex-Mito abundance may reflect tumor-associated metabolic remodeling, systemic inflammation, or altered host–tumor interactions, potentially leading to diffrerent patterns in NSCLC patients and healthy individuals. It is also plausible that Ex-Mito may hold diagnostic value only in specific pathophysiological contexts. Beyond their abundance, qualitative features such as mitochondrial integrity or functionality may be more relevant for distinguishing between healthy and diseased states. For example, Calderón et al [^80^] recently demonstrated that melanoma cells can release dysfunctional mitochondria, supporting the idea that Ex-Mito release is context-dependent and associated with pathological conditions rather than constitutive cellular turnover.

Our data points to an association of Fcir-mtDNA concentration with both Ex-Mito and cir-nDNA in HI, but not with cir-nDNA in NSCLC patients. While our data suggest suggest that Fcir-mtDNA may be produced under certain physiological conditions, notably the degradation or instability of Ex-Mito in the circulation, they also suggest that distinct mechanisms governing the extracellular release of nuclear and mitochondrial DNA in NSCLC patients (such as EVs release, vesicular transport, enhanced stability through macromolecules association, and platelets-based release as induced from an inflammatory response or a more general immune response). Additional studies are needed to confirm this hypothesis, which could provide mechanistic insight into the strong diagnostic potential of Fcir-mtDNA.

### Structural association in blood circulation

Fluorescence microscopy additionally revealed associations between Ex-Mito, and various Ex-Mito “vehicles” such as platelets, DNA fibers and circulating microclots, and did so under pre-analytical conditions which preclude platelet activation. The presence of mitochondria at the surface of platelets is not surprising, given their propensity to release mitochondria upon activation, as noted above. Although mitochondria have been reported in association with the platelet surface, current evidence suggests that these observations primarily reflect dynamic and context-dependent processes, rather than a stable membrane localization. Ex-Mito have been shown to bind circulating platelets, forming detectable mitochondria–platelet complexes *in vivo* [^2^]. Taken together, these findings highlight the need for careful interpretation, given that the distinction between intracellular relocalization, transient membrane association, and true extracellular binding remains technically challenging and may account for inconsistencies across studies.

The association of mitochondria with circulating microclots was even more unexpected. These later structures were identified by Prof. Pretorius’s research group, particularly in the context of LC [^81^]. Their formation appears to be initiated by structural changes in fibrin toward an amyloid-like state, leading to complexes capable of incorporating a variety of molecules [^82^]. We observed elevated levels of circulating microclots as well as an increased average microclot size following the acute phase of the disease, confirming the findings of previous studies which used both fluorescence microscopy and flow cytometry to observe LC microclots [^15^]. The persistence of these microclots following the acute phase of the disease may represent a key contributor to the pathogenesis of LC. The detection of Ex-Mito on platelet surfaces and within microclots raises the possibility that circulating mitochondria participates in coagulation-associated or immunothrombotic processes. Significantly, our study’s use of platelet activation inhibition protocols in our study demonstrates that Ex-Mito detection is not solely an artifact of *ex vivo* platelet activation, reinforcing our conclusion that these structures are present *in vivo*.

Our work revealed a structural association between Ex-Mito and circulating DNA fiber forming aggregates of varying sizes (1–5 µm). We speculate that these structures likely originate from circulating NETs [^83^] since MPO and DNA colocalized in these circulating aggregrates. Note, mtDNA, as well as nDNA, was previously found following NETs formation, especially following “live” Netosis. We previously reported that circulating NETs may also associate with other aggregates, such as microclots [^15^]. Observation of Ex-Mito associated with microclots in the circulation was likewise observed in the circulation of Long COVID patients (Supplementary Figure S2). Moreover, the previously unreported association between Ex-Mito and DNA was detected in these patients (Supplementary Figure S3). The fact that fluorescent microscopy images tend to show much higher number of DNA/Ex-Mito aggregates in Long COVID patients as compared to healthy individuals might be explained by higher presence of circulating NETs resulting to the low grade inflammation in these patients.

Our fluorescence microscopy data further suggest that NET-associated Ex-Mito may exist either in free form or enclosed within EVs. Given the substantial structural association of Ex-Mito with circulating microclots or NET debris, these interactions could contribute to enhanced Ex-Mito stability within the circulation. Further studies are warranted to define the specific biological and physiological roles of these newly identified blood-borne entities.

Our work demonstrates the versatility of the transportation within the bloodstream of mitochondrial genetic material (either in a free form or encapsulated within EVs, associated with the surface of platelets, or linked to microclots or DNA fiber aggregates (Figure 8). In addition, mtDNA was previously found associated to cells [^9^] or exosomes [^14^]. These distinct forms and associations may confer different biological functions, which either act directly or as signaling molecules, particularly in the context of immunology, inflammation, and coagulation.

### Limitations

Several limitations of this study should be acknowledged. The cohort size is relatively modest, and the analysis is confined to a single cancer type and a limited range of disease stages. Larger, longitudinal studies will be necessary to establish the specificity, sensitivity, and temporal dynamics of Ex-Mito as cancer biomarkers. Although we demonstrate a significant presence of EV-associated Ex-Mito independent of platelet activation, further investigation is required to accurately quantify Ex-Mito populations (Ex-Mito, EV-Ex-Mito, platelet derived Ex-Mito, aggregates or macromolecular associated Ex-Mito,…) and to decipher their biological roles and diagnostic potential more precisely. Additionally, while our data f point to an abundance of Ex-Mito in the bloodstream, functional studies will be essential to directly assess their metabolic and immunomodulatory activities across diverse clinical contexts.

## Conclusion

Our study reports a comprehensive characterization of Ex-Mito in peripheral blood, demonstrating their enrichment, structural integrity, and disease-associated modulation in lung cancer. By integrating optimized pre-analytical procedures with complementary molecular, imaging, and sequencing approaches, we establish Ex-Mito as a distinct and quantifiable circulating entity and provide a practical framework for future research and biomarker development. Our findings help reconcile previously reported discrepancies in cir-mtDNA levels and underscore the critical importance of pre-analytical conditions. Our findings also highlight and explain the importance of distinguishing between Ex-Mito, EV-encapsulated Ex-Mito, mitochondrial debris, and free or EV-encapsulated Fcir-mtDNA (Figure 8). Moreover, we reveal that Ex-Mito use platelet membranes, microclots or DNA fibers aggregates as vehicles into the circulation (Figure 8). Further studies are needed to better characterize these circulating forms and to clarify their respective biological release mechanisms and roles. In addition, this study highlights the importance of assessing the integrity and functional status of extracellular mitochondria (Ex-Mito) to better define their potential as diagnostic markers in cancer and other pathophysiological conditions.

Overall, our findings univocally confirm that Ex-Mito are present in the bloodstream predominantly as structurally intact entities. By establishing a robust methodological framework for their detection and quantification, this work lays the foundation for future investigations into the physiological functions of Ex-Mito, their potential as diagnostic or prognostic biomarkers in oncology and beyond, and their possible therapeutic exploitation for organ-targeted transfer.

## Material and methods

### Blood samples and ethical approval

Microscopy studies were performed in Prof. E. Pretorius laboratory at the Stellenbosch University, South Africa, while all other studies were performed in Prof. A.R Thierry laboratory, INSERM, France.

For microscopy studies, nine samples were collected in South Africa, comprising five healthy control (female, 30; female, 30; female, 56; female, 36; and female, 27). All samples collected in South Africa were obtained under approval from the Health Research Ethics Committee (HREC) of Stellenbosch University (project ID: #31384). The study utilized anonymized samples from the Stellenbosch University Blood Laboratory Biorepository (project ID: #28804). All participants provided voluntary informed consent, including consent for sample storage and future use in ethically approved studies. All procedures were conducted in accordance with the Declaration of Helsinki, the South African Guidelines for Good Clinical Practice, and the Ethical Guidelines for Research of the South African Medical Research Council.

In other studies, blood samples were obtained from healthy volunteers (n = 29) through the Etablissement Français du Sang (EFS; agreement no. PLER2024-003-R). Blood samples from patients with six stage IV colorectal cancer (Panirinox study; NCT02980510/ EUCT 2024-510645-34-00) and ten patients with stage I–III non-small cell lung cancer (NSCLC; Lungdoc study; NCT05165160) were collected at Montpellier Cancer Institute (ICM, Val d’Aurelle) and CHU Montpellier, respectively. All participants provided written informed consent in accordance with French regulatory and ethical guidelines. A table of individual characteristics for comparing healthy individuals and cancer patients is provided (Table S2).

### Plasma isolation and cfDNA extraction for quantitative studies

Four types of blood collection tubes (10 mL or 6 mL; Streck, EDTA, STR-NA, and citrate) were evaluated under multiple centrifugation conditions, including 1,200 x g and 16,000 x g, both before and after freezing. For clarification and simplicity, throughout this study we referred to the plasma obtained following centrifugation at 1,200 x g for 10 minutes at 4°C as 1.2G plasma; and referred to the plasma obtained from 1,2G plasma following centrifugation at 16,000 x g for 10 minutes at 4°C as 16G plasma. For each condition, plasma and the corresponding pellet fractions obtained at 1,200 x g (1,2G pellets) and two centrifugations at 1,200 then 16,000 x g (16G pellets) were collected and analyzed. 16G pellets were resuspended in 70 µL of phosphate-buffered saline (PBS) and stored at -80°C. Circulating cell-free DNA (cirDNA) was extracted from 1 mL of plasma and from the pellet fractions using the QIAamp DNA Mini Blood Kit (Qiagen), following the manufacturer’s Blood and Body Fluid protocol with specific modification as previously reported [^84^]. DNA extracts were stored at −20 °C until further analysis.

### Isolation of mitochondria by preparing platelet-poor plasma from fresh whole blood with inhibition of *in vitro* platelet activation

This specific procedure was performed as previously reported [^85^]. Briefly, whole blood collected in citrate tubes was slowly transferred into a 15 mL Falcon tube. Prostaglandin E1 (PGE-1) was added at 0.713 µL per 2,000 µL of whole blood, followed by the addition of Citrate Dextrose Solution A at a ratio of 1:11 (v/v) relative to the blood volume. The mixture was incubated for 10 minutes at room temperature. Samples were centrifuged at 200 x g for 10 minutes at room temperature, and the supernatant was carefully collected. This supernatant underwent a second centrifugation at 200 x g for 10 minutes at room temperature, after which the resulting supernatant was again isolated. A subsequent centrifugation step was performed at 1100 x g for 10 minutes at room temperature. The resulting supernatant was collected and filtered through a 0.45 µm syringe filter to remove residual platelets and cellular debris. The filtrate was then centrifuged at 16000 x g at room temperature to obtain a pellet containing mitochondria, which was resuspended in 50 µL of phosphate-buffered saline (PBS).

Alternatively, neutrophil were isolated by differential centrifugation: whole blood was diluted with PBS in a 1:1 ratio. The diluted whole blood was layered over Histopaque 1077 in a ratio of 2 (wholeblood): 1 (histopaque), and centrifuged for 30 minutes at 400 x g. After centrifugation, the granulocyte layer was isolated and washed with PBS before being centrifuged at 400x g for 10 minutes. The granuclocyte layer was re-isolated, and any remaining contaminating red blood cells were lysed before undergoing a final centrifugation at 400x g for 10 minutes. The final pellet was re-suspended in 1mL sterile PBS.

### Fluorescence microscopy analysis of extracellular mitochondria in stored platelet poor plasma

The isolated pellet was stained with 50 µL MitoTracker™ Deep Red (ThermoFischer Scientific^TM^, M22426) and 2 µL CellMask™ Green Plasma membrane stain (ThermoFischer Scientific^TM^, C37608) for 30 minutes in the dark. After washing with 100 µL PBS, the mitochondrial pellet was re-isolated and re-suspended in 10 µL PBS.

A 5 µL drop was placed on a clean microscope slide with a cover slip. Samples were viewed using a Zeiss Axio Observer 7 fluorescence microscope equipped with a Plan-Apochromat 63×/1.4 Oil DIC M27 objective (Carl Zeiss Microscopy, Munich, Germany). For Cell Mask Green the excitation wavelength of 450-488 nm and an emission range of 499-529 nm was set for imaging. For MitoTracker Deep Red^TM^, the excitation wavelength was set at 615–646 nm and emission at 659– 759 nm.

### Fluorescence microscopy of extracellular mitochondria associated with microclots in platelet-poor plasma (fresh whole blood)

Whole blood samples were collected into citrate tubes and processed on the day of collection. Samples were centrifuged at 3000 ×g for 15 min to separate blood components. Platelet poor plasma (PPP) was carefully aliquoted without disturbing the buffy coat and stored at -80°C for later downstream analyses or used fresh on the day of collection. A 48 µL fraction of Platelet poor plasma was stained with 2 µL of AmyTracker 520 and 50 µL MitoTracker Deep Red^TM^ working solution and incubated in the dark for 30 minutes. For staining with Thioflavin T (ThT), a 49 µL fraction of Platelet poor plasma was stained with 1 µL of ThT and 50 µL MitoTracker Deep Red^TM^ working solution and incubated in the dark for 30 minutes.

A 3 µL volume of sample was placed on a clean microscope slide and examined using a Zeiss Axio Observer 7 fluorescence microscope equipped with a Plan-Apochromat 63×/1.4 Oil DIC M27 objective (Carl Zeiss Microscopy, Munich, Germany). For both Thioflavin T and AmyTracker 520 the excitation wavelength of 450-488 nm and an emission range of 499-529 nm was set for imaging. For MitoTracker Deep Red^TM^, the excitation wavelength was set at 615–646 nm and emission at 659–759 nm.

### Quantitative PCR analysis

Quantitative PCR (qPCR) was performed using primers targeting the KRAS gene (circulating nuclear DNA, cir-nDNA) and the MT-CO3 gene (circulating mitochondrial DNA, cir-mtDNA), generating 67 bp amplicons as previously described. Reactions were carried out in triplicate in a 25 μL final volume using a CFX96 real-time PCR system (Bio-Rad) and CFX Manager software v3.0. Each reaction contained 12.5 μL SsoAdvanced Universal SYBR Green Supermix, primers at a final concentration of 0.3 pmol/μL, nuclease-free water, and 5 μL of DNA extract.

Thermal cycling consisted of an initial denaturation step at 95°C for 3 min, followed by 40 cycles of 95°C for 10 s and 60°C for 30 s. Melting curve analysis was performed from 55°C to 90°C with 0.2°C increments. Serial dilutions of genomic DNA from the DIFI cell line were used to generate standard curves for absolute quantification. Negative controls were included in duplicate for each experiment, and commercial genomic DNA (Promega) was used as an internal quality control.

Several parameters were calculated: the mitochondrial-to-nuclear ratio (MNR) was defined as the concentration of cir-mtDNA divided by the concentration of cir-nDNA. The percentage of mitochondrial DNA was calculated as [cir-mtDNA / (cir-mtDNA + cir-nDNA)] × 100. Ex-Mito was defined as the difference between cir-mtDNA concentrations measured in 1,2G and 16G plasma.

### Fluorescence microscopy of extracellular mitochondria associated with platelets and extracellular DNA fibers in buffy coat

Whole blood samples were collected into citrate tubes and processed on the day of collection. Samples were centrifuged at 3000 x g for 15 min to separate blood components. Platelet poor plasma (PPP) was carefully aliquoted without disturbing the buffy coat and stored at -80°C for later downstream analyses. The buffy coat fraction was retained for fluorescence-based analysis of extracellular DNA (NET-associated structures), platelet activation and mitochondrial analysis.

A volume of 25 µL of the buffy coat was transferred to a clean tube, after which three fluorescent stains were added. For DNA and NET-associated structure visualization, 50µL of Hoechst 33342 (CAT# 62749, Thermo Fisher Scientific, Waltham, MA, USA) was added to a final concentration of 2.5µg/mL. Platelet surface P-selectin was detected using 20µL of PE-conjugated anti-CD62P antibody (IM1759U, Beckman Coulter, Brea, CA, USA). Mitochondrial material was visualized by adding 50µL of MitoTracker Deep Red (CAT# M22426, Thermo Fisher Scientific, Waltham, MA, USA) to a final concentration of 37.5nM. Stained samples were incubated for 30 min at room temperature in the dark. Following incubation, a 10 µL drop of the stained buffy coat was placed onto a clean microscope slide and gently covered with a coverslip.

Samples were viewed using a Zeiss Axio Observer 7 fluorescence microscope equipped with a Plan-Apochromat 63×/1.4 Oil DIC M27 objective (Carl Zeiss Microscopy, Munich, Germany). For Hoechst 33342, the excitation wavelength was set at 370-400nm with emission at 410-440nm. PE-conjugated CD62P was visualized using excitation at 540-570nm and emission at 577-607nm. For MitoTracker Deep Red, the excitation wavelength was set at 615-646nm and emission at 659-759nm.

Some of the isolated mitochondrial pellets, as described above, were also analyzed using Hoechst 33342, CD62-P PE and MitoTracker Deep Red as described in this section. To evaluate the possible interactions between the mitochondria and inflammatory agents, one isolated mitochondria pellet sample was also exposed to 5µg/mL South African Variant spike protein (40591-V08H10, Biocom Africa, South Africa).

### Scanning transmission electron microscopy of isolated mitochondria

Isolated mitochondria (as described above) were fixed in EM fixative (2.5% glutaraldehyde and 4% formaldehyde in 0.1 M phosphate buffer (PBS), pH 7.4) for a minimum of 24 hours at 4 °C. Following fixation, the sample was washed three times in 0.1 M PBS for 5 minutes per wash. It was then incubated in 2% Osmium for 90 minutes at 4 °C, followed by an overnight incubation in 1% Uranyl acetate at 4 °C. Between each incubation step, samples were washed three times with distilled water (dH₂O). Dehydration was achieved by immersing the samples in a progressive ethanol series (20%, 50%, 70%, 90%, and 100%), with each step lasting 10 minutes at 4 °C. This was followed by incubation first in 100% ethanol and subsequently 100% acetonitrile, each for 10 minutes at room temperature. Resin infiltration was carried out by gradually increasing the concentration of EPON resin diluted in acetonitrile at room temperature, according to the following sequence: 50:50 acetonitrile: EPON for 90 min, 25:75 acetonitrile: EPON for 90min, and finally 100% EPON overnight. The following day, the resin was replaced with fresh 100% EPON, and samples were polymerized in a sealed container at 60 °C for 48 hours. After embedding, the resin block was trimmed to the region of interest (ROI) and sectioned using a Leica UC7 ultramicrotome (Leica Microsystems, Austria) equipped with a 45° diamond knife (Diatome). Sections of approximately 100 nm thickness were collected on silicon nano wafers and mounted onto aluminium stubs using carbon tape. Imaging was performed using an Apreo VolumeScope (Thermo Fisher Scientific, Netherlands), and image acquisition was conducted with Thermo Fisher Scientific’s Xt Microscopy software.

### Illumina library preparation and sequencing

Double-stranded DNA libraries were prepared using the NEBNext® Ultra™ II DNA Library Prep Kit according to the manufacturer’s instructions. A minimum of 1 ng of cfDNA was used as input without prior fragmentation. Following end repair and A-tailing, Illumina paired-end adapters were ligated, and libraries were purified using SPRI beads. Libraries were enriched by 11 cycles of PCR using unique dual-index primers, followed by an additional SPRI bead purification. Bead size-selection conditions were optimized to retain small DNA fragments, with insert sizes of approximately 70 bp.

Final libraries were quantified by qPCR to ensure appropriate loading and a minimum of 1.5 million clusters per library. Sequencing was performed on an Illumina NovaSeq platform using paired-end 100 bp reads. Image analysis and base calling were performed using Illumina Real-Time Analysis software with default parameters.

Adapters were removed using Cutadapt v1.10, and reads shorter than 20 bp after trimming were discarded. Trimmed reads were aligned to the human reference genome (GRCh38) using the Burrows–Wheeler Aligner (BWA-MEM v0.7.15). Insert sizes were extracted from aligned BAM files using the TLEN field for read pairs with insert sizes between 0 and 1000 bp. Fragment size distributions were calculated at single–base-pair resolution as the ratio of fragments of a given size to the total number of fragments between 0 and 400 bp. Curve smoothing was performed using a sliding window approach over 50 consecutive fragment sizes.

### Nanopore library preparation and sequencing

Long-read sequencing was performed to characterize the complete mitochondrial genome. Libraries were prepared from circulating DNA using the Rapid Sequencing Kit (SQK-RBK114.24, Oxford Nanopore Technologies) according to the manufacturer’s instructions. DNA underwent transposase-mediated tagmentation, enabling simultaneous fragmentation and adapter attachment, followed by addition of the rapid adapter mix and a 5-minute incubation at room temperature.

Libraries were loaded onto R10.4.1 flow cells (FLO-FLG114) and sequenced on a MinION Mk1B device for 12–24 hours, depending on pore activity and input material. Basecalling was performed using Guppy v6.5.7 in Super Accuracy (SUP) mode. De novo assembly of mitochondrial genomes was carried out using an automated pipeline evaluating Flye and Canu assemblers to select the optimal assembly. Fragment size distributions were derived from aligned BAM files and expressed as the ratio of reads of a given size to the total number of reads.

We estimated as one fragment number as the background level. It was subtracted to the fragment number when estimating the mtDNA mass proportion in function of the fragment size.

### Statistical analysis

Statistical analyses were performed using GraphPad Prism v6.01. When appropriate, data were log-transformed prior to analysis. The effects of tube type and centrifugation conditions were evaluated using two-way ANOVA, while diffences between cancer patients and healthy individuals were assessed using the Mann Withney U test. A p value < 0.05 was considered statistically significant (*p < 0.05, **p < 0.01, ***p < 0.001, ****p < 0.0001).

## Acknowledgements

We are personally grateful to Dr. Thibault Mazard (ICM, Institut du Cancer de Montpellier), Prof. Marc Ychou (ICM, Institut du Cancer de Montpellier) and Philippe Blache (IRCM, Institut de Recherche en Cancérologie de Montpellier) for their collaboration and support. We thank Marie Vitasek for helpful contribution and Janica Theron from the CAF Electron Microscopy Unit in South Africa for her assistance in the preparation of imaging of the STEM samples. We extend our gratitude to all the patients and healthy donors who participated in this study.

## Declaration of Generative AI and AI-assisted technologies in the writing process

The authors used ChatGPT (OpenAI) to refine language, grammar, and syntax in the preparation of some parts of this manuscript. All content was verified and approved by the authors.

---

**Figure S1:**
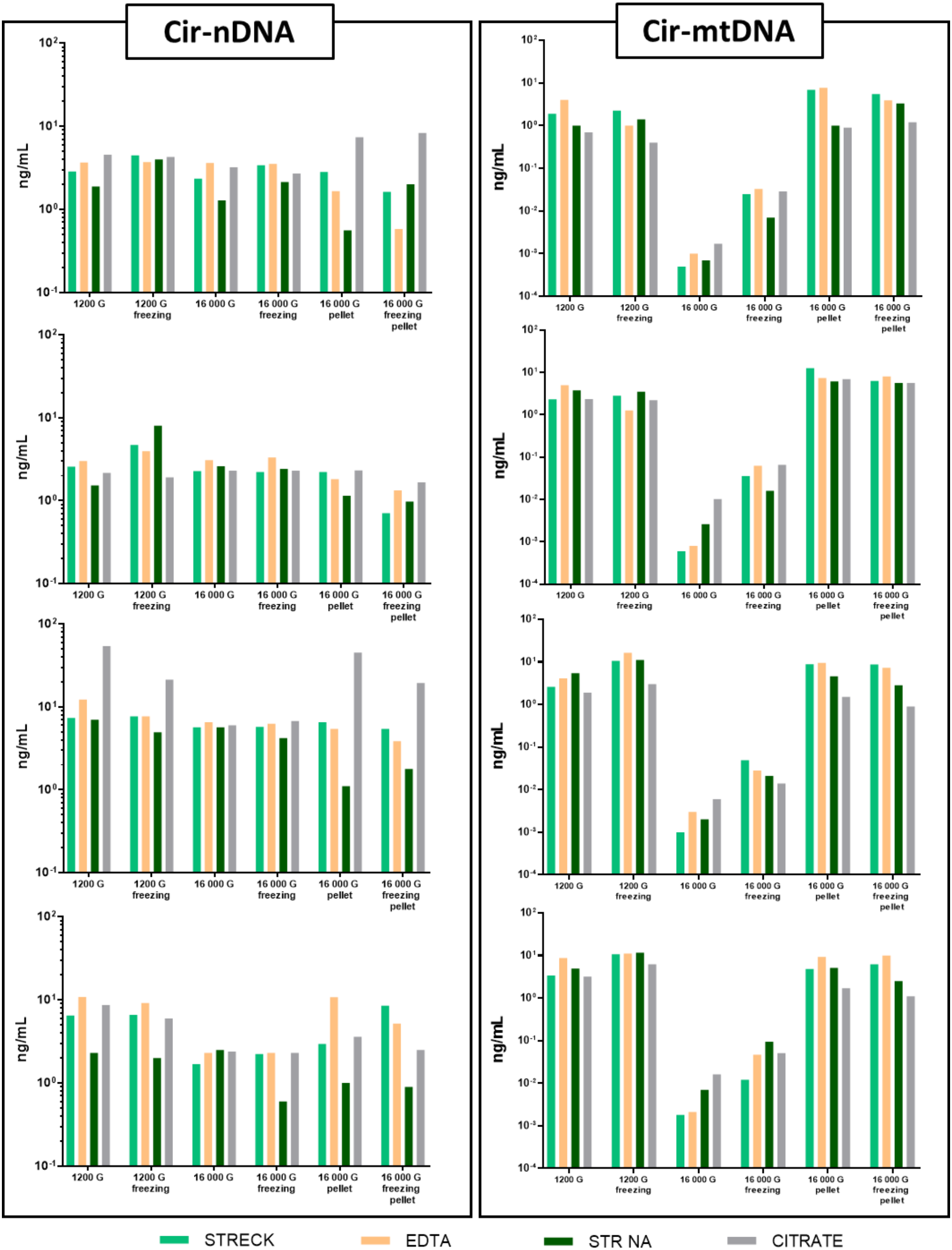
DNA concentration in the plasma of four healthy individuals in respect to mitochondrial (cir-mtDNA) or nuclear (cir-nDNA) cirDNA origin, blood derived milieux or blood collection tube types.

**Figure S2.**
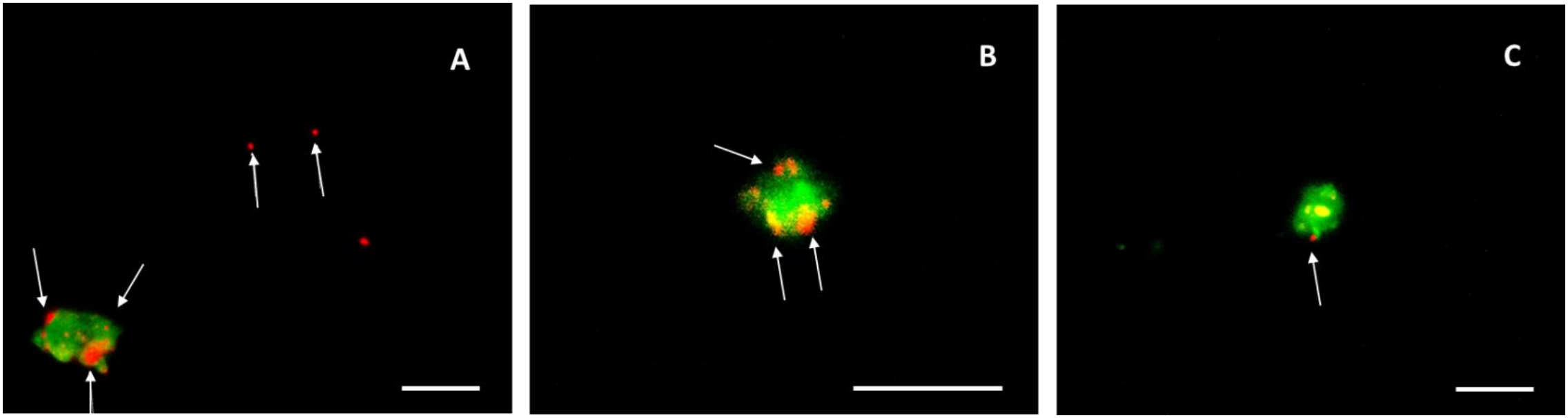
: Fluorescence microscopy images from blood derived samples. A, micrograph of platelets from the buffy coat from blood sample from one Long COVID stained with Hoechst (blue), CD62P PE (pink) and MitoTrackerTM Deep Red (red). B and C, buffy coat from blood of a Long COVID patient prepared without platelet activation stained with Hoechst and MitoTrackerTM Deep Red. A-C, correspond to the same long covid patient. Scale bar: 5 µm.

**Figure S3:**
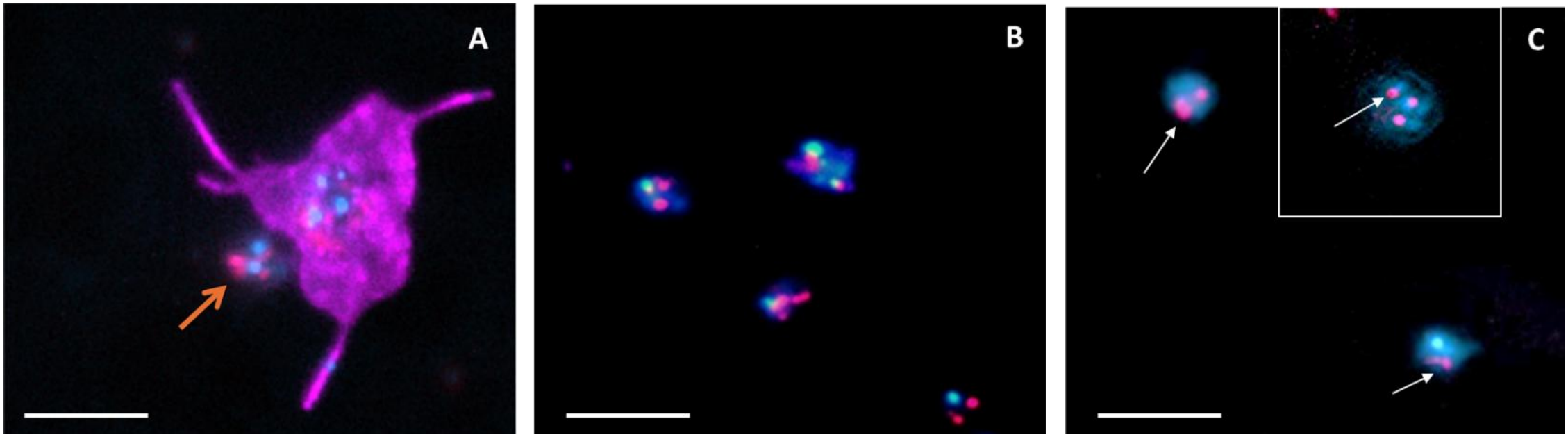
Fluorescence microscopy images showing Ex-Mito from 16 G pellets from long COVID patients: A, B and C are images of platelet poor plasma from different long COVID patients. A-C, scale bar: 5 µm. Rationale of Suppl. Fig. S2 and S3: In order to strengthen the evidence for structural associations with both microclots and circulating DNA, we examined blood samples from LC patients (four participants diagnosed with Long COVID (female, 53; male, 40; female, 46; and male, 57), in whom we previously reported an increase in microclot size [16] and an association with NET-derived DNA [15]. As shown in Figure 3 A-C, Ex-Mito (red) are readily observed both as cell-free entities and in association with platelet membrane (pink, Figure 4A), or larger microclots (green, Figure 3 O-M) or aggregates of DNA fibers in the blood of LC patients (blue, Figure 4 B-C). All Long COVID participants had experienced persistent symptoms for more than three months following initial infection. Reported symptoms included brain fog, chronic fatigue, post-exertional malaise, shortness of breath, depression, anxiety, sleep disturbances, tinnitus, and joint and muscle pain. All samples collected in South Africa were obtained under approval from the Health Research Ethics Committee (HREC) of Stellenbosch University (project ID: #31384).

**Table S1:** mtDNA concentration values as determined by qPCR in plasma of NSCLC patients and healthy individuals. In comparison are the relative frequencies of the peak hight from the same samples as determined by Nanopore. Interval: min-max values.

| Children carousel chestnut tree that's lie always say to you morning son |  |  | **16G pellets** |  |  |  |  | **16G plasma** |  |  |  |  | **Relative frequency as determined by Nanopore** |
| **Samples ID** | **Clinical status** | **DNA origin** | **[cirDNA], ng/ml** | **Copies/ml** | **MNR (ng/ml)** | **MNR (copies/ml)** | **% mtDNA (ng)** | **[cirDNA], ng/ml** | **Copies/ml** | **MNR** | **MNR (copies)** | **% mtDNA (ng)** | **Peak 16-17 kbp** |
|---|---|---|---|---|---|---|---|---|---|---|---|---|---|
| HI 001 | HI | Nuclear | 2.8 | 8.40E+03 | 2.3 | 6.00E+05 | 69.2% | 2.3 | 7.49E+03 | 2.78E-04 | 6.73E+01 | 0.028% | 0.046 |
|  |  | Mitochondrial | 6.3 | 5.04E+09 |  |  |  | 0.00063 | 5.04E+05 |  |  |  |  |
| HI 002 | HI | Nuclear | 1.4 | 4.20E+03 | 4.0 | 1.07E+06 | 80.0% | 7.7 | 2.55E+04 | 5.65E-04 | 1.37E+02 | 0.057% | 0.012 |
|  |  | Mitochondrial | 5.6 | 4.48E+09 |  |  |  | 0.00437 | 3.50E+06 |  |  |  |  |
| HI 003 | HI | Nuclear | 2.8 | 8.40E+03 | 5.5 | 1.47E+06 | 84.6% |  |  |  |  |  | 0.019 |
|  |  | Mitochondrial | 15.4 | 1.23E+10 |  |  |  | 0.00218 | 1.74E+06 |  |  |  |  |
| HI 004 | HI | Nuclear | 1.4 | 4.20E+03 | 5.5 | 1.47E+06 | 84.6% |  |  |  |  |  | 0.020 |
|  |  | Mitochondrial | 7.7 | 6.16E+09 |  |  |  | 0.00596 | 4.77E+06 |  |  |  |  |
| HI 005 | HI | Nuclear |  |  |  |  |  | 5.1 | 1.68E+04 | 1.00E-04 | 2.42E+01 | 0.010% | 0.033 |
|  |  | Mitochondrial | 4.9 | 3.92E+09 |  |  |  | 0.00051 | 4.08E+05 |  |  |  |  |
| HI 006 | HI | Nuclear |  |  |  |  |  | 5.7 | 1.88E+04 | 1.09E-04 | 2.64E+01 | 0.011% | 0.054 |
|  |  | Mitochondrial | 4.9 | 3.92E+09 |  |  |  | 0.00062 | 4.96E+05 |  |  |  |  |
| HI 007 | HI | Nuclear |  |  |  |  |  | 7.5 | 2.46E+04 | 2.17E-04 | 5.26E+01 | 0.022% | 0.038 |
|  |  | Mitochondrial | 7 | 5.60E+09 |  |  |  | 0.00162 | 1.30E+06 |  |  |  |  |
| Median nuclear [min-max] |  |  | 2.1 [1.4-2.8] | 6.30E+03 [4.20E+03-8.40E+03] | 4.75 [2.3-5.5] | 1.27E+06 [6.00E+05-1.47E+06] | 82.3 [69.2-84.6] | 5.7 [2.3-7.7] | 1,88E+04 [7.5E+03-2.5E+04] | 2.17E-04 [1.0E-04-5.65E-04] | 5.26E+01 [2.42E+01-1.37E+02] | 0.022% [0.010-0.057] | 0.033 [0.012 – 0.054] |
| Median mitochondrial [min-max] |  |  | 6.3 [4.9-15.4] | 5.04E+09 [3.92E+09-1.23E+10] |  |  |  | 0.00162 [0.00051-0.00596] | 1.3E+06 [4.1E+05-4.8E+06] |  |  |  |  |
| LD 001 | NSCL cancer | Nuclear | 9.1 | 2.73E+04 | 1.00 | 2.67E+05 | 50.0% | 13.25 | 4.37E+04 | 5.39E-04 | 1.31E+02 | 0.054% | 0.013 |
|  |  | Mitochondrial | 9.1 | 7.28E+09 |  |  |  | 0.00714 | 5.71E+06 |  |  |  |  |
| LD 002 | NSCL cancer | Nuclear | 4.9 | 1.47E+04 | 2.57 | 6.86E+05 | 72.0% | 6.57 | 2.17E+04 | 5.33E-03 | 1.29E+03 | 0.530% | 0.070 |
|  |  | Mitochondrial | 12.6 | 1.01E+10 |  |  |  | 0.035 | 2.80E+07 |  |  |  |  |
| LD 003 | NSCL cancer | Nuclear | 56 | 1.68E+05 | 0.19 | 5.00E+04 | 15.8% |  |  |  |  |  | 0.018 |
|  |  | Mitochondrial | 10.5 | 8.40E+09 |  |  |  |  |  |  |  |  |  |
| LD 004 | NSCL cancer | Nuclear | 7 | 2.10E+04 | 0.20 | 5.33E+04 | 16.7% |  |  |  |  |  | 0.015 |
|  |  | Mitochondrial | 1.4 | 1.12E+09 |  |  |  |  |  |  |  |  |  |
| LD 005 | NSCL cancer | Nuclear | 21.7 | 6.51E+04 | 0.32 | 8.60E+04 | 24.4% | 7.37 | 2.43E+04 | 1.00E-03 | 2.42E+02 | 0.100% | 0.046 |
|  |  | Mitochondrial | 7 | 5.60E+09 |  |  |  | 0.00737 | 5.90E+06 |  |  |  |  |
| LD 006 | NSCL cancer | Nuclear | 5.6 | 1.68E+04 | 1.75 | 4.67E+05 | 63.6% | 14.36 | 4.74E+04 | 7.33E-03 | 1.78E+03 | 0.727% | 0.026 |
|  |  | Mitochondrial | 9.8 | 7.84E+09 |  |  |  | 0.10519 | 8.42E+07 |  |  |  |  |
| LD 007 | NSCL cancer | Nuclear | 11.2 | 3.36E+04 | 0.31 | 8.33E+04 | 23.8% | 54.52 | 1.80E+05 | 3.60E-04 | 8.72E+01 | 0.036% | 0.084 |
|  |  | Mitochondrial | 3.5 | 2.80E+09 |  |  |  | 0.0196 | 1.57E+07 |  |  |  |  |
| LD 008 | NSCL cancer | Nuclear | 2.8 | 8.40E+03 | 1.00 | 2.67E+05 | 50.0% | 18.99 | 6.27E+04 | 3.61E-04 | 8.74E+01 | 0.036% | 0.018 |
|  |  | Mitochondrial | 2.8 | 2.24E+09 |  |  |  | 0.00685 | 5.48E+06 |  |  |  |  |
| LD 009 | NSCL cancer | Nuclear | 11.9 | 3.57E+04 | 0.82 | 2.20E+05 | 45.2% | 22.56 | 7.44E+04 | 1.94E-03 | 4.71E+02 | 0.194% | 0.035 |
|  |  | Mitochondrial | 9.8 | 7.84E+09 |  |  |  | 0.04387 | 3.51E+07 |  |  |  |  |
| LD 010 | NSCL cancer | Nuclear | 36.12 | 1.08E+05 | 0.14 | 3.77E+04 | 12.4% | 13.53 | 4.46E+04 | 2.61E-03 | 6.33E+02 | 0.260% | 0.085 |
|  |  | Mitochondrial | 5.11 | 4.09E+09 |  |  |  | 0.03531 | 2.82E+07 |  |  |  |  |
| Median nuclear [min-max] |  |  | 10.15 [2.8-56] | 3.045E+04 [8.40E+03-1.68E+05] | 0.57 [0.14-2.57] | 1.53E+05 [3.77E+04-6.86E+05] | 34.8 [12.4-72] | 13.9 [6.6-54.5] | 4.6E+04 [2.2E+04-1.8E+05] | 1.9E-03 [3.6E-04-7.3E-03] | 4.7E+02 [8.7E+01-1.8E+03] | 0.194% [0.036-0.073] | 0.031 [0.013 – 0.085] |
| Median mitochondrial [min-max] |  |  | 8.05 [1.4-12.6] | 6.44E+09 [1.12E+09-1.01E+10] |  |  |  | 0.0273 [0.00685-0.105] | 2.2E+07 [5.5E+06-8.4E+07] |  |  |  |  |

**Table S2:** Characteristics of healthy individuals and cancer patients whose blood was examined in the exploratory study.

|  | **Number of individuals** | **Age (years)** |  |  | **Gender** |  |
|  |  | **Mean** | **Median** | **Range** | **Male** | **Female** |
|---|---|---|---|---|---|---|
| **Healthy individuals** | 29 | 40.5 | 36 | 25-65 | 55% | 45% |
| **Cancer patients** |  |  |  |  |  |  |
| Lung, stage I-III | 10 | 70 | 69.5 | 53-83 | 60% | 40% |
| CRCm, stage IV | 6 | 63.67 | 67.5 | 45-74 | 67% | 33% |
| All cancer | 16 | 67.62 | 69.5 | 45-83 | 63% | 38% |

